# Learning Single-Cell Connectomes by Bridging Anatomy and Dynamics

**DOI:** 10.64898/2026.12.08.772462

**Authors:** Longxiao Yuan, Yina Wei, Changliang Guo, Liangyi Chen, Hanchuan Peng

**Author notes:** Correspondence: Hanchuan Peng < >.

## Abstract

We propose **NEXUS** (**N**etwork **E**stimation e**X**ploiting a **U**nified **S**tructure), a structural constraint framework designed to reconstruct high-resolution functional connectomes from neural activity recorded at the single-cell resolution within a shared and targeted anatomical scaffold also derived from single-resolution neuronal connectivity. NEXUS integrates a mouse structural connectome derived from single-neuron reconstructions with Neuropixels recordings comprising 75,708 pseudo-neurons from 459 sessions. The reconstructed networks showed at least 2-fold higher cross-stage preservation of strong connections and network communities than conventional functional-connectivity (FC) methods. To further demonstrate its generalizability, NEXUS was also applied to single-cell-resolution calcium imaging across multiple cortical regions in five mice. NEXUS captured task-related regional reconfiguration, demonstrating its applicability across recording modalities. Our results highlight an original paradigm by anchoring state-specific functional networks to a common anatomical reference, and establish a foundation for direct and interpretable comparisons of functional connectome groups across various brain states.

## Introduction

The connectome provides a systematic description of the physical wiring of the nervous system and serves as a central framework for understanding how large-scale brain organization supports information processing (Beiran and Litwin-Kumar, 2025; Heilbronner et al., 2026). Long-range axonal projections define the structural connectome (SC) and constrain signal transmission across neurons and brain regions (Etemadyrad et al., 2024; Yeh, 2022). Coordinated neural activity along these pathways gives rise to the functional connectome (FC). Cognitive processes such as perception, learning, memory, and behavior emerge from neural dynamics operating under these anatomical constraints (Beiran and Litwin-Kumar, 2025; Breakspear, 2017; Suárez et al., 2020; Vyas et al., 2020). This structure–function relationship motivates an analytical framework in which functional interactions can vary across neural states while remaining interpretable within a common anatomical scaffold.

Structural and functional connectomes are commonly constructed and analysed as separate network representations. Structural connectivity can be measured at different spatial scales using diffusion-based imaging, mesoscale tract tracing, and electron microscopy reconstruction. These approaches differ in directionality, anatomical coverage, reconstruction burden, and imaging volume (Goubran et al., 2019; Karan et al., 2022; Shapson-Coe et al., 2024; Van Essen et al., 2012; Zingg et al., 2014). Functional connectivity faces a different problem. Conventional FC methods quantify statistical dependencies among neural signals. Anatomical information is commonly introduced after network estimation, instead of defining the functional interaction space from the outset (Anastasiou et al., 2022; Liu et al., 2025). As a result, functional networks from different behavioral states are often compared without a common anatomical reference. This makes it difficult to determine whether observed differences reflect functional reweighting of the same anatomical pathways or variation introduced by unconstrained network estimation (Hindriks et al., 2016; Liu et al., 2025; Lurie et al., 2020). A key methodological challenge is therefore to develop a learning-based framework that directly reconstructs functional networks within a shared anatomical scaffold and establishes their reliability across independent datasets.

Recent progress in large-scale anatomical and electrophysiological datasets has provided a key opportunity to break through the above limitations (Jiang et al., 2025; Qi et al., 2025; Siegle et al., 2021; Steinmetz et al., 2019).

Whole-brain single-cell morphological reconstructions now enable the estimation of near-synaptic connectivity based on potential axon–dendrite contacts and bouton distributions. These estimates provide a biologically grounded structural scaffold with unprecedented coverage (Xiong et al., 2025). In parallel, large-scale Neuropixels recordings allow millisecond-resolved monitoring of neuronal activity across hundreds of brain regions, capturing population dynamics at a temporal scale relevant for neural computation (Findling et al., 2025; International Brain Laboratory et al., 2025). These resources provide complementary information at different scales: single-neuron reconstructions inform the anatomical scaffold, while Neuropixels recordings provide pseudo-neuron activity that can be aggregated into the same regional space. NEXUS integrates these sources to reconstruct time-varying regional functional interactions within an anatomical scaffold.

A practical framework for this problem should integrate temporal neural activity with anatomical connectivity while allowing functional interactions to vary across behavioral states. Because ground-truth time-resolved functional graphs are generally unavailable, we developed **NEXUS** (**N**etwork **E**stimation e**X**ploiting a **U**nified **S**tructure), a self-supervised learning framework for reconstructing dynamic functional connectomes. The structural connectome defines the candidate connections, while neural activity provides the temporal information used to estimate their functional weights. We evaluated NEXUS against conventional FC methods and alternative structural priors, and assessed the reproducibility of independently reconstructed networks across non-overlapping recording-session subsets. We further examined task-related regional reconfiguration in Neuropixels-derived networks and independently applied NEXUS to calcium-imaging recordings from five mice to assess its applicability across recording modalities and sampling scales.

## Results

### NEXUS reconstructs functional connectomes within an anatomical scaffold

Reconstructing functional connectomes under anatomical constraints requires a framework that jointly models temporal neural activity, network interactions, and anatomical information from the structural connectome. Neural activity fluctuates over time, functional interactions are nonlinear, state-dependent, and limited by potential anatomical connections (Allen et al., 2014; Breakspear, 2017; Hutchison et al., 2013; Shine et al., 2016; Suárez et al., 2020). Previous studies have incorporated anatomical information into computational models to estimate signed and asymmetric connection weights (Tanner et al., 2024), predict neural responses (Lappalainen et al., 2024), and investigate network dynamics (Luppi et al., 2026). These studies address distinct modeling objectives. Here, we developed NEXUS as a self-supervised framework for reconstructing time-varying functional graphs. These graphs serve as the primary model output, enabling systematic comparisons of functional network organization across behavioral states within a shared anatomical scaffold.

To establish the anatomical and functional basis for NEXUS, we integrated our recent mesoscale connectome of a mouse brain (Xiong et al., 2025) with independent large-scale Neuropixels recordings (International Brain Laboratory et al., 2025). The structural connectome was derived from probabilistic synapse prediction using fully reconstructed single neurons and comprises 90 brain regions **(Fig. 1A)**, expandable to 148 regions when cortical layers are considered. The Neuropixels dataset comprises 459 recording sessions collected across 12 laboratories under a common behavioral paradigm. After unified preprocessing, 75,708 high-quality pseudo-neurons spanning 201 brain regions were retained **(Fig. 1B)**. For state-dependent analysis, we divided each trial into three stages: visual stimulation before wheel movement (Stage I), active wheel movement (Stage II), and post-task feedback (Stage III) **(Fig. 1C)**. Stage III included a water reward after successful trials and a noise penalty after failed trials.

**Figure 1.**
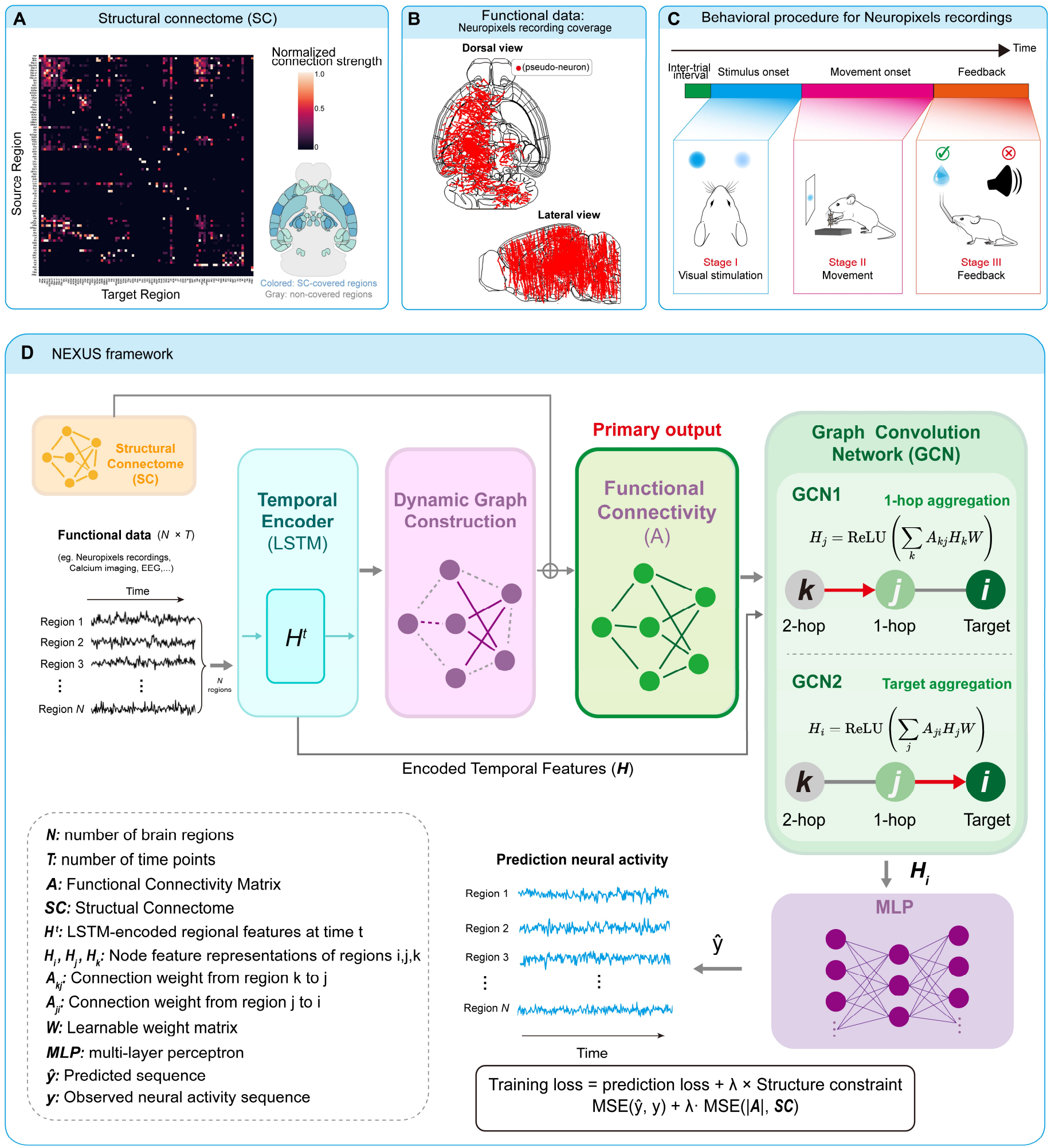
NEXUS reconstructs dynamic functional connectomes within an anatomical scaffold. **A**. Structural connectivity matrix (Xiong et al., 2025). The inset in the lower-right corner illustrates the spatial distribution of brain regions included in the connectome in a horizontal view. **B**. Spatial distribution of 75,708 pseudo-neurons (red dots) obtained from 459 sessions across 139 mice in 12 laboratories during a decision-making task integrating sensory, motor, and cognitive components. Neuronal recording sites are registered to and projected onto horizontal (top) and sagittal (bottom) planes of the Allen Mouse Brain Common Coordinate Framework version 3 (CCFv3) (Wang et al., 2020). **C**. Behavioral task and stage definitions. For downstream analyses, we defined three stages: Stage I (Visual stimulation), Stage II (Movement), and Stage III (Feedback). **D**. Schematic overview of NEXUS.

Analyses were restricted to the 89 regions shared by the anatomical and electrophysiological datasets. For each brain region, spike counts from all retained pseudo-neurons were pooled across trials and recording sessions within each normalized time bin to construct regional activity traces. Accordingly, NEXUS reconstructs region-level functional interactions using pseudo-neuron-derived activity within an anatomical scaffold informed by single-neuron reconstructions. Regional activity was first encoded with an LSTM to capture temporal dynamics. These temporal features were combined with learnable regional embeddings and passed to a gated graph-learning module to estimate signed interaction weights. The structural connectome defined the candidate edge space and constrained the magnitude of the inferred interactions, while the temporal features allowed these weights to vary over time. The resulting dynamic graph was then used for graph convolution, allowing each region to integrate information from structurally connected neighbors. NEXUS directly reconstructed time-varying functional interactions within the anatomical scaffold. A multilayer perceptron was then used to estimate the subsequent activity segment. Together with structural regularization, this encouraged the inferred graphs to retain temporal information while satisfying the anatomical constraints **(Fig. 1D & Methods)**.

We further evaluated the robustness of NEXUS concerning both the choice of temporal encoder and the optimization settings. Substituting the LSTM encoder with a Transformer-based encoder (Vaswani et al., 2017) yielded dynamic graphs that exhibited similar structural stability and convergence, with both architectures demonstrating comparable training dynamics **(Fig. S1)**. Subsequently, we assessed 64 combinations of batch size, dropout rate, and structural-constraint weight for each behavioral stage. The inferred functional connectomes remained moderately to highly consistent across these hyperparameter configurations (**Fig. S2, S3A–C**). To obtain representative and well-converged FC reconstructions for subsequent analyses, we established a systematic selection strategy based on two complementary criteria: training convergence and mean FC consistency across hyperparameter configurations. The configuration with the lowest summed rank was selected as the Top1-ranked configuration for each stage. Across all three stages, the selected configurations showed stable training behavior, with decreasing loss and largely stable connection strengths. The proportions of positive and negative connections also converged rapidly and remained stable after the initial training period **(Fig. S4)**.

### NEXUS exhibits consistent regional organization and signed network structure

We subsequently examined whether the regional organization inferred by NEXUS was preserved across different anatomical resolutions. NEXUS was applied using structural priors either with or without cortical-layer information, and regional signed strength centrality was compared between the two reconstructions. Across all behavioral stages, the Signed Strength Centrality (SSC) values showed moderate correlations (*r* = 0.499 ~ 0.607; **Fig. 2A–C**). Similar results were obtained for the second-ranked hyperparameter configurations (*r* = 0.381 ~ 0.629; **Fig. S5**). These results indicate that the inferred regional organization was moderately preserved across anatomical resolutions and was not specific to the Top1-ranked configuration.

**Figure 2.**
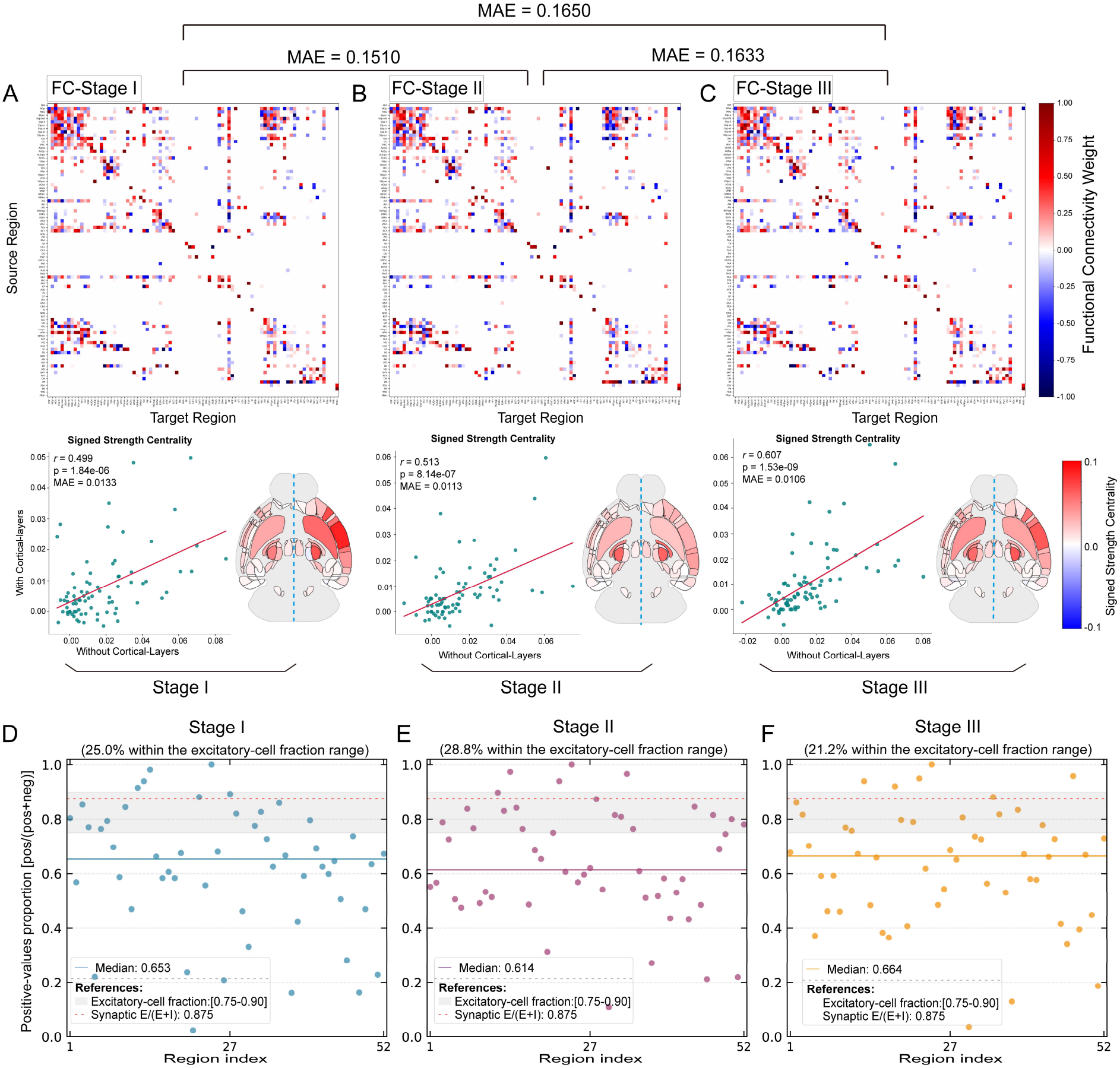
Technical assessment of NEXUS reconstruction stability, analytical robustness and signed-network plausibility. **A–C**. Top, average functional connectomes for Stages I–III, with pairwise MAE values indicated. Bottom, linear correlation between signed strength centrality (SSC) computed from connectomes without cortical-layer information versus that computed with cortical-layer information. **r**, Pearson correlation coefficient; **P**, statistical significance; **MAE**, mean absolute error. SSC values for each region are mapped onto the mediolateral–anteroposterior (ML–AP) brain plane as heatmaps (left hemisphere: with cortical-layer information; right hemisphere: without cortical-layer information). **D-F**. Regional proportions of positive functional interactions across Stages I–III. Only regions with at least five connections were included. Solid lines indicate median values. The grey shaded region denotes the reported range of excitatory neuronal proportions, and the red dashed line indicates the reported proportion of excitatory synapses.

We also compared the overall network organization across the three behavioral stages. Pairwise MAE was 0.1510 for Stage I–II, 0.1650 for Stage I–III, and 0.1633 for Stage II–III **(Fig. 2A–C)**, indicating that the stage-specific connectomes were broadly similar while retaining measurable differences. This overall pattern was also observed when cortical-layer information was included **(Fig. S3D)**. These results show that the three stage-specific connectomes shared a common overall organization while differing in a subset of functional connections.

We then examined the signed organization of the inferred connectomes. The median regional proportions of positive functional interactions were 0.653, 0.614, and 0.664 across Stages I–III, respectively **(Fig. 2D–F)**. This proportion was lower than the reported fraction of excitatory synapses (0.875) and slightly below the reported mesoscale range of excitatory-cell composition (0.75–0.90) (Alreja et al., 2022; Iascone et al., 2020). These measures describe distinct levels of neural organization. Nevertheless, the predominance of positive interactions is broadly consistent with the prevalence of excitatory components in neural circuits and suggests that excitatory and inhibitory influences may contribute to the signs of the inferred interactions.

### NEXUS improves cross-state network consistency over conventional FC methods

To benchmark NEXUS against conventional functional connectivity methods, we constructed Pearson, Spearman, Ledoit–Wolf regularized partial correlation (Partial-LW), and mutual information (MutualInfo) networks from the same regional population activity signals **(Fig. 3A)**. These methods capture linear correlation, rank-based association, conditional dependence, and nonlinear statistical dependence, respectively. In contrast, NEXUS additionally incorporates the structural connectome and reconstructs directed functional interactions within an anatomically constrained edge space. This design allowed us to compare NEXUS with several commonly used FC representations derived from the same neural signals.

**Figure 3.**
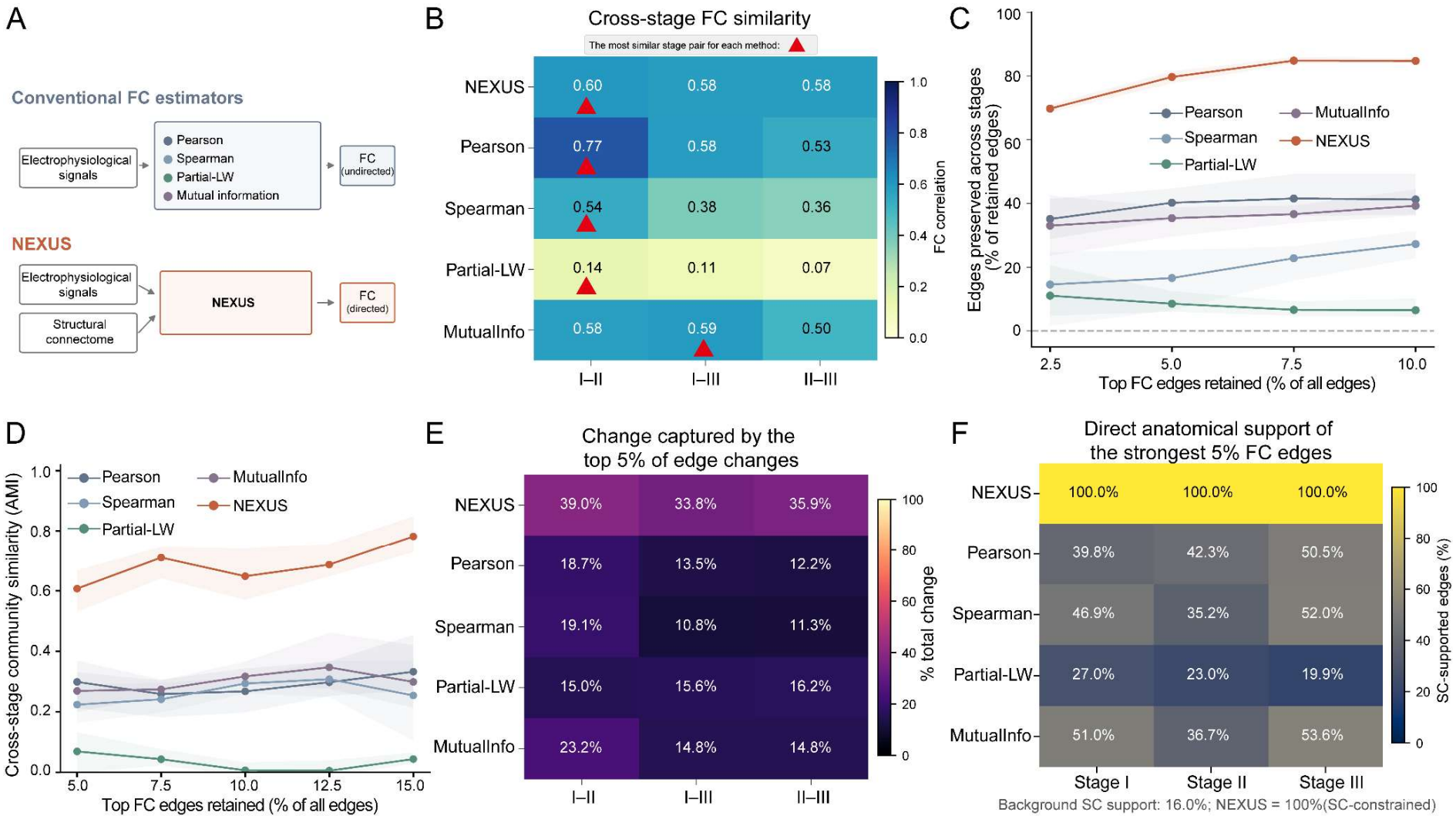
NEXUS preserves coherent network organization beyond conventional functional connectivity estimators. **A**. Benchmark design. Pearson, Spearman, Partial-LW, and MutualInfo were calculated from the same population electrophysiological signals, whereas NEXUS additionally incorporated the structural connectome to reconstruct directed FC. **B**. Cross-stage similarity of whole FC matrices. Higher values indicate greater preservation of overall network organization. **C**. Chance-corrected preservation of the strongest connections across stages. Higher values indicate greater retention of the same strong region pairs beyond chance expectation. Lines show means across the three stage comparisons; shading indicates the range. **D**. Cross-stage preservation of network communities quantified by adjusted mutual information (AMI) after retaining the strongest 5-15% of edges. Higher AMI indicates more similar mesoscale organization. **E**. Percentage of total connectivity change explained by the 5% most altered edges. Higher values indicate more concentrated, rather than diffuse, state-dependent reconfiguration. **F**. Proportion of the strongest 5% FC edges supported by direct structural connectivity. The background SC support was 16.0%. NEXUS was 100% by construction.

We first compared the overall FC organization across behavioral stages. Pearson, Spearman, and Partial-LW showed the same general pattern as NEXUS: Stage I–II exhibited the highest similarity, whereas Stage I–III and Stage II–III showed comparable, generally lower similarities **(Fig. 3B)**. The input electrophysiological signals followed a similar trend, with pairwise correlations of 0.773 for Stage I–II, 0.496 for Stage I–III, and 0.353 for Stage II–III. MutualInfo was the main exception to this pattern. Thus, although NEXUS constrains functional interactions within a common anatomical scaffold, it retained the overall pattern of cross-stage similarity observed in the input activity.

We next asked whether cross-stage consistency extended to strong connections and mesoscale network organization. After correcting edge overlap for chance, NEXUS showed at least twofold higher preservation of the strongest 2.5-10% of connections than Pearson, Spearman, Partial-LW, and MutualInfo **(Fig. 3C)**. We then applied Louvain community detection to the strongest 5-15% of connections. NEXUS maintained cross-stage AMI values of approximately 0.6-0.8, representing at least a twofold increase over the conventional methods **(Fig. 3D)**. Because NEXUS uses a common anatomical edge space, we further evaluated all methods within the SC-supported connection space, defining network densities relative to anatomically connected region pairs **(Fig. S6)**. Under this matched anatomical support, NEXUS still showed greater strong-edge and community preservation than the conventional FC estimators.

High cross-stage consistency did not eliminate stage-specific differences. In NEXUS, the strongest 5% of connectivity changes accounted for 33.8-39.0% of total edge-weight variation, revealing concentrated functional reconfiguration within the anatomical scaffold. For the Pearson, Spearman, Partial-LW, and MutualInfo methods, the corresponding proportions were predominantly around 10%-25% **(Fig. 3E)**. Among the strongest 5% of FC edges, approximately 20-55% of connections from conventional methods had direct structural support **(Fig. 3F)**. All NEXUS connections were restricted to the structurally supported edge space by construction. Overall, these results reveal a concentration of stage-dependent FC changes within the anatomically constrained network.

### NEXUS reconstructions are reproducible across independent session subsets

To evaluate the reproducibility of NEXUS-derived functional connectivity (FC), we randomly divided recording sessions into two non-overlapping subsets (a and b) of approximately equal size **(Fig. 4A)**. Brain regions with substantial differences in spike counts between subsets were excluded using a relative imbalance threshold of 0.25. NEXUS was then trained independently on each subset using the stage-specific Top1-ranked hyperparameter configurations identified above. We repeated this procedure using five random seeds (12, 22, 32, 42, and 52). The corresponding splits retained 32, 32, 31, 30, and 36 brain regions, respectively.

**Figure 4.**
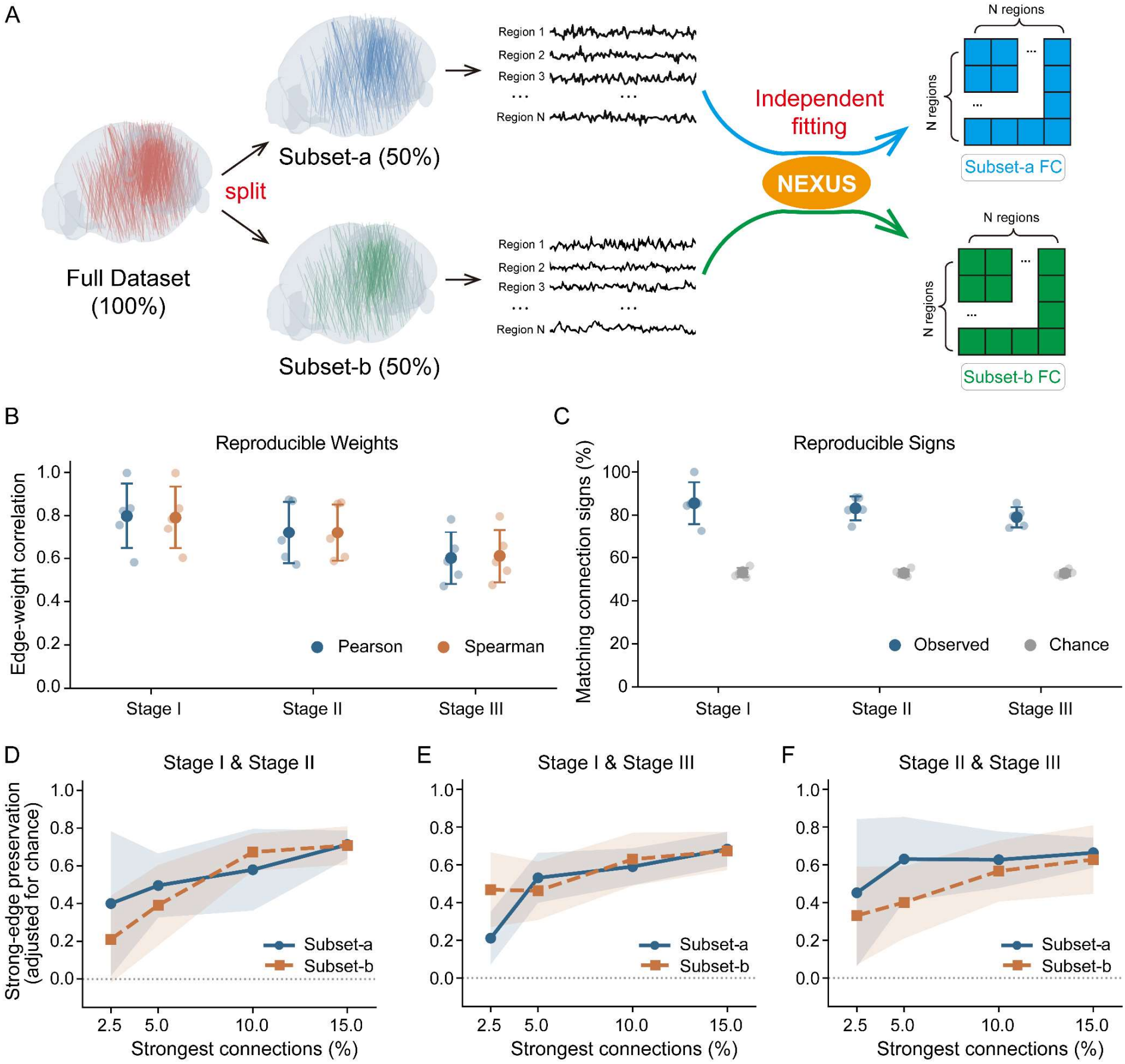
Reproducibility of NEXUS-derived functional connectivity across independent session subsets. **A**. Recording sessions were randomly divided into two non-overlapping subsets, and NEXUS was trained independently on each subset. The procedure was repeated with five random splits. **B**. Pearson and Spearman correlations of FC weights between subsets across three stages. **C**. Percentage of connections with matching signs between subsets, compared with chance-level agreement. **D–F**. Chance-corrected preservation of the strongest 2.5–15% of connections across stages, calculated separately for each subset. All analyses used SC-supported directed connections among shared brain regions, excluding self-connections. Small points and thin lines represent individual splits; large points and thick lines indicate means. Error bars and shaded areas indicate ± SD.

We first compared FC edge weights between independently trained subsets within each behavioral stage. Median Pearson and Spearman correlations generally ranged from 0.6 to 0.8, indicating moderate to high reproducibility of the inferred connectivity patterns **(Fig. 4B)**. Connection signs also showed substantial agreement, typically matching for approximately 80-90% of edges between subsets, compared with chance levels of approximately 50-55% **(Fig. 4C)**. We next examined whether the cross-stage preservation of strong connections was maintained across independent model fits. When retaining the strongest 2.5-15% of connections, preservation varied between subsets at lower network densities but became more similar at higher densities, particularly at 15% **(Fig. 4D–F)**. These findings support the reproducibility of overall FC weight and sign organization. Cross-stage strong-edge preservation profiles were also broadly similar across independently trained subsets.

We further assessed the reproducibility of stage-dependent FC changes at the individual-connection level **(Fig. S7)**. We selected the connections with the largest changes in subset-a and evaluated them in subset-b. We then repeated the analysis in the opposite direction. Across the three stage comparisons, the selected connections showed moderate consistency in the direction of FC changes after correction for chance. Their change magnitudes in the held-out subset were also greater than those of the remaining connections. These findings indicate partial reproducibility of prominent stage-dependent changes, with greater variability at the individual-connection level than in the overall stage-specific FC patterns. Together, these analyses demonstrate reproducible large-scale functional organization across independent NEXUS fits. Individual stage-dependent connection changes showed greater variability.

### NEXUS reveals task-related network reconfiguration

Having established the consistency and reproducibility of NEXUS-derived networks, we next examined whether they captured functional reconfiguration associated with behavioral transitions. Difference matrices were calculated as Stage II−I, Stage III−I, and Stage III−II, with sign reversals identified separately **(Fig. 5A–C)**. To examine their biological relevance, we used the regional weighted sign-flip rate (WSFR) to characterize the frequency and magnitude of sign changes. We then compared WSFR with neurotransmitter-class diversity, quantified by the Shannon entropy of excitatory, inhibitory, and modulatory classes from independent MERFISH data. WSFR showed a modest positive correlation with neurotransmitter-class diversity (*r* = 0.287, P = 0.0215). Similar associations were observed after separately adjusting for regional edge count, cell number and volume. Bootstrap resampling and leave-one-region-out analyses further supported the robustness of this association **(Fig. S8)**.

**Figure 5.**
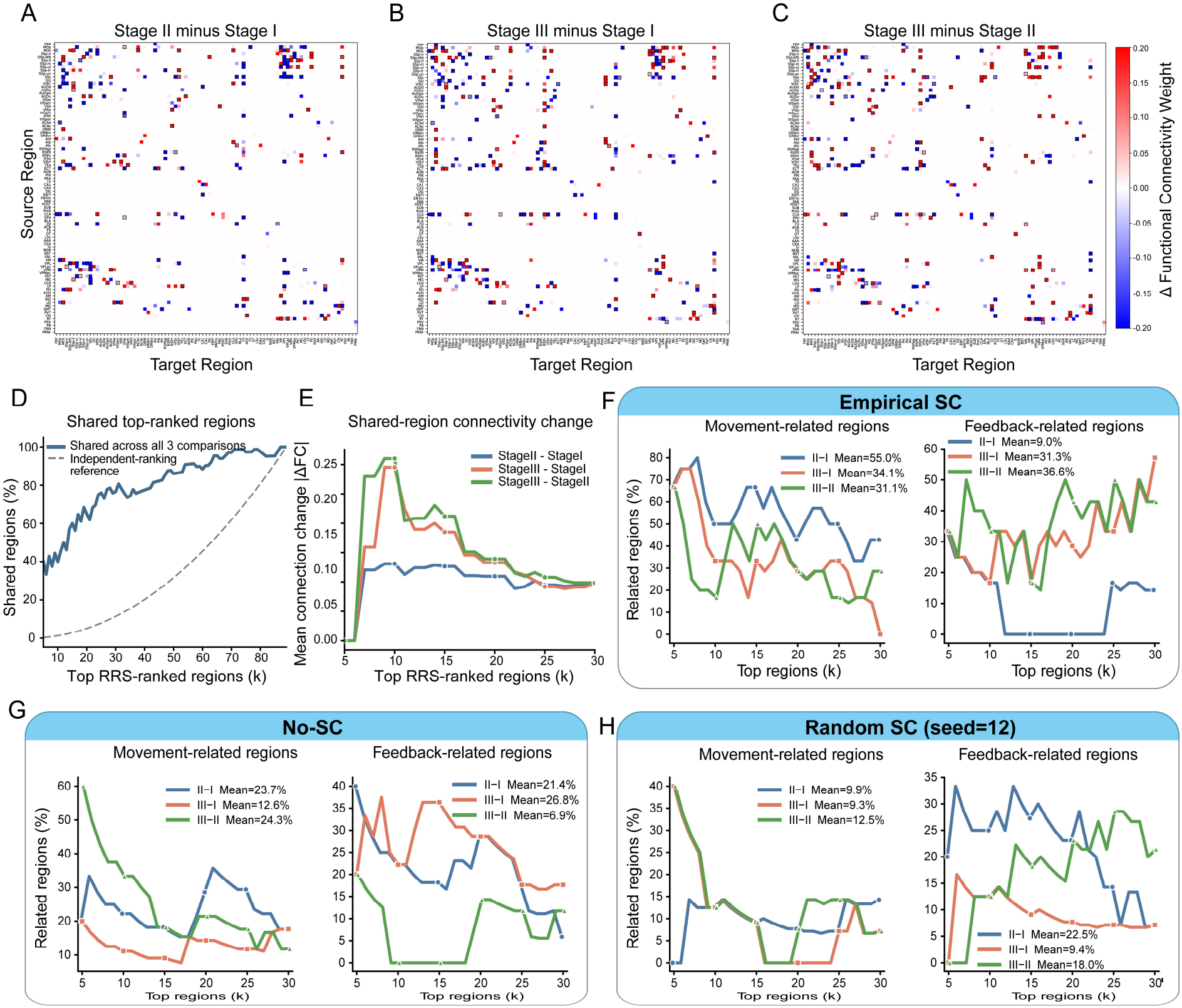
State-dependent organization of NEXUS-derived connectomes. **A–C**. Pairwise FC difference matrices for Stage II−I (**A**), Stage III−I (**B**), and Stage III−II (**C**). Red and blue indicate positive and negative changes in signed FC weights, respectively. Black boxes highlight connections exhibiting sign reversals between stages. **D**. Overlap of the top k RRS-ranked regions across all three stage comparisons. The dashed line represents the expected overlap under independently randomized rankings. **E**. Mean absolute FC change between regions ranked in the top k across all three comparisons. Higher values indicate greater connectivity changes within these shared regions. **F-H**. Proportions of movement-related and feedback-related regions among the top k RRS-ranked regions under empirical SC (F), No-SC (G), and Random SC (seed = 12; H). Regions shared across all three stage comparisons were excluded. Blue, orange, and green indicate Stage II−I, Stage III−I, and Stage III−II, respectively. Mean values indicate the average proportions across the displayed k range (5–30).

To summarize regional involvement, we calculated the Regional Reconfiguration Score (RRS; **Fig. S9 and Methods**). This score combines total edge-weight change, the number of high-change edges, and Path Participation Change (PPC). We then visualized these changes as differential networks, with RRS indicating regional involvement and edge properties showing the direction and magnitude of connectivity changes **(Fig. S10)**. These differences capture state-dependent reweighting of signed functional interactions along anatomically supported pathways.

Regions with high RRS showed substantial overlap across the three stage comparisons **(Figure 5D)**. The highest-ranked shared regions also exhibited the largest mean absolute changes in functional connectivity, with these values gradually decreasing as lower-ranked regions were included **(Figure 5E)**. Among the three comparisons, Stage III−II showed the largest changes within the shared regions. Together, these results indicate that stage-dependent functional reconfiguration was concentrated in a partially overlapping set of brain regions.

The regional reconfiguration patterns also aligned with the behavioral transitions **(Fig. 5F)**. After excluding high-RRS regions shared across all three comparisons, movement-related regions were most frequent in Stage II−I (55.0% on average). The corresponding proportions were 34.1% for Stage III−I and 31.1% for Stage III−II. Feedback-related regions showed the opposite pattern, with the highest proportion in Stage III−II (36.6%), followed by Stage III−I (31.3%) and Stage II−I (9.0%). Thus, the transition from visual stimulation to movement showed a higher representation of movement-related regions, whereas transitions involving feedback showed higher representation of feedback-related regions.

We next asked whether these task-related patterns depended specifically on the empirical SC or could arise from structural regularization alone. NEXUS was therefore evaluated with No-SC, Random SC (seeds 12, 22, 32, 42, and 52), Uniform-weight SC (all weights set to 0.5), Weight-preserved SC, and Degree-preserved SC controls. The alternative structural priors produced reductions in cross-stage variation comparable to the empirical SC, despite showing much weaker anatomical correspondence **(Table 1)**. This suggests that structural constraints can stabilize reconstructed networks without preserving their anatomically grounded organization.

**Table 1.**
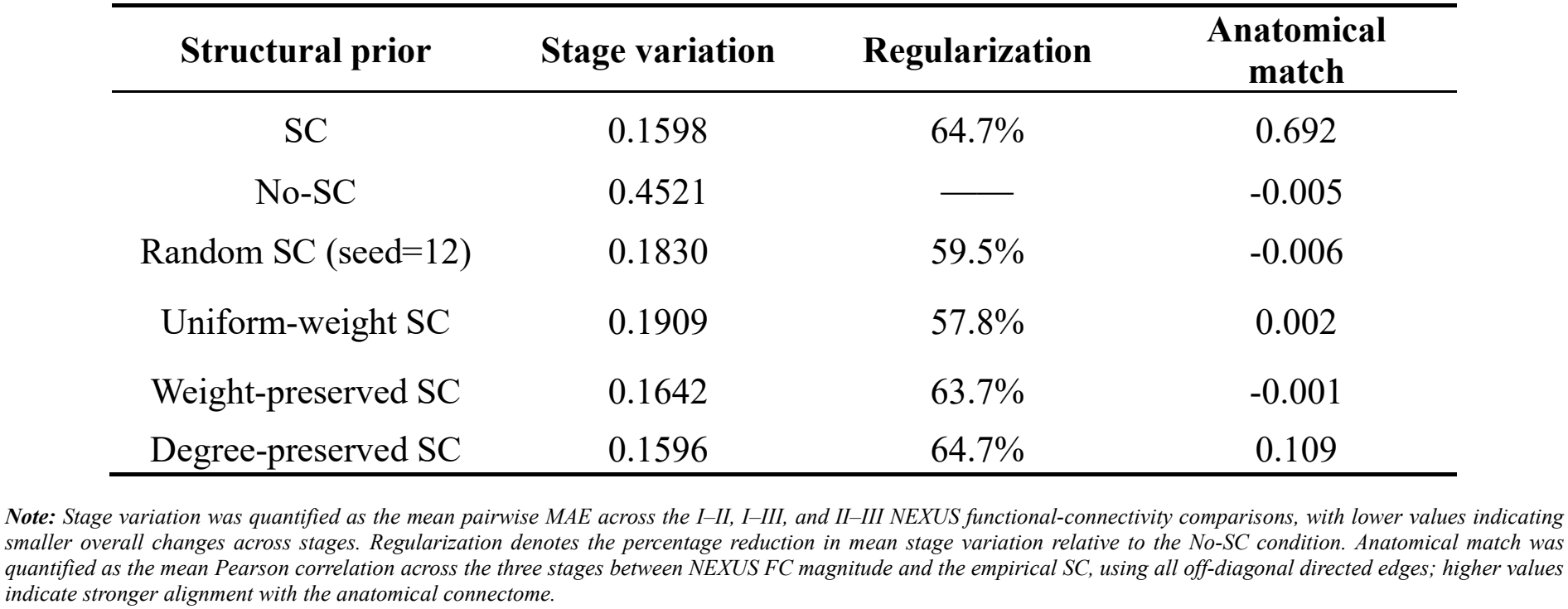
Effects of structural priors on NEXUS regularization and structural correspondence.

| **Structural prior** | **Stage variation** | **Regularization** | **Anatomical match** |
|---|---|---|---|
| SC | 0.1598 | 64.7% | 0.692 |
| No-SC | 0.4521 | —— | -0.005 |
| Random SC (seed=12) | 0.1830 | 59.5% | -0.006 |
| Uniform-weight SC | 0.1909 | 57.8% | 0.002 |
| Weight-preserved SC | 0.1642 | 63.7% | -0.001 |
| Degree-preserved SC | 0.1596 | 64.7% | 0.109 |

***Note:*** *Stage variation was quantified as the mean pairwise MAE across the I–II, I–III, and II–III NEXUS functional-connectivity comparisons, with lower values indicating smaller overall changes across stages. Regularization denotes the percentage reduction in mean stage variation relative to the No-SC condition. Anatomical match was quantified as the mean Pearson correlation across the three stages between NEXUS FC magnitude and the empirical SC, using all off-diagonal directed edges; higher values indicate stronger alignment with the anatomical connectome.*

We then examined whether these controls reproduced the task-related regional patterns observed with the empirical SC. Under the empirical SC, movement-related regions were most prominent in Stage II−I, whereas feedback-related regions were most prominent in Stage III−II. This pattern was not consistently reproduced by the control conditions **(Fig. 5F–H and Fig. S11)**. For example, under No-SC, movement-related regions showed similar proportions in Stage II−I and Stage III−II (23.7% and 24.3%, respectively). Across the Random SC seeds and the Weight-preserved and Degree-preserved controls, the relative prominence of movement- and feedback-related regions varied across stage comparisons. Thus, although alternative structural priors produced similar levels of network stabilization, the empirical SC showed the clearest correspondence between regional reconfiguration and behavioral transitions.

### NEXUS extends to calcium imaging at the individual-animal level

Finally, we tested whether NEXUS could reconstruct functional connectomes from a different recording modality and at the individual-animal level. Unlike the population-level Neuropixels analysis, the calcium-imaging dataset provided sufficient within-animal coverage for independent reconstruction (Guo et al., 2026). We therefore fitted NEXUS separately to recordings from five mice during spontaneous exploration and obtained one average functional connectome for each animal **(Fig. 6A; Fig. S12)**.

**Figure 6.**
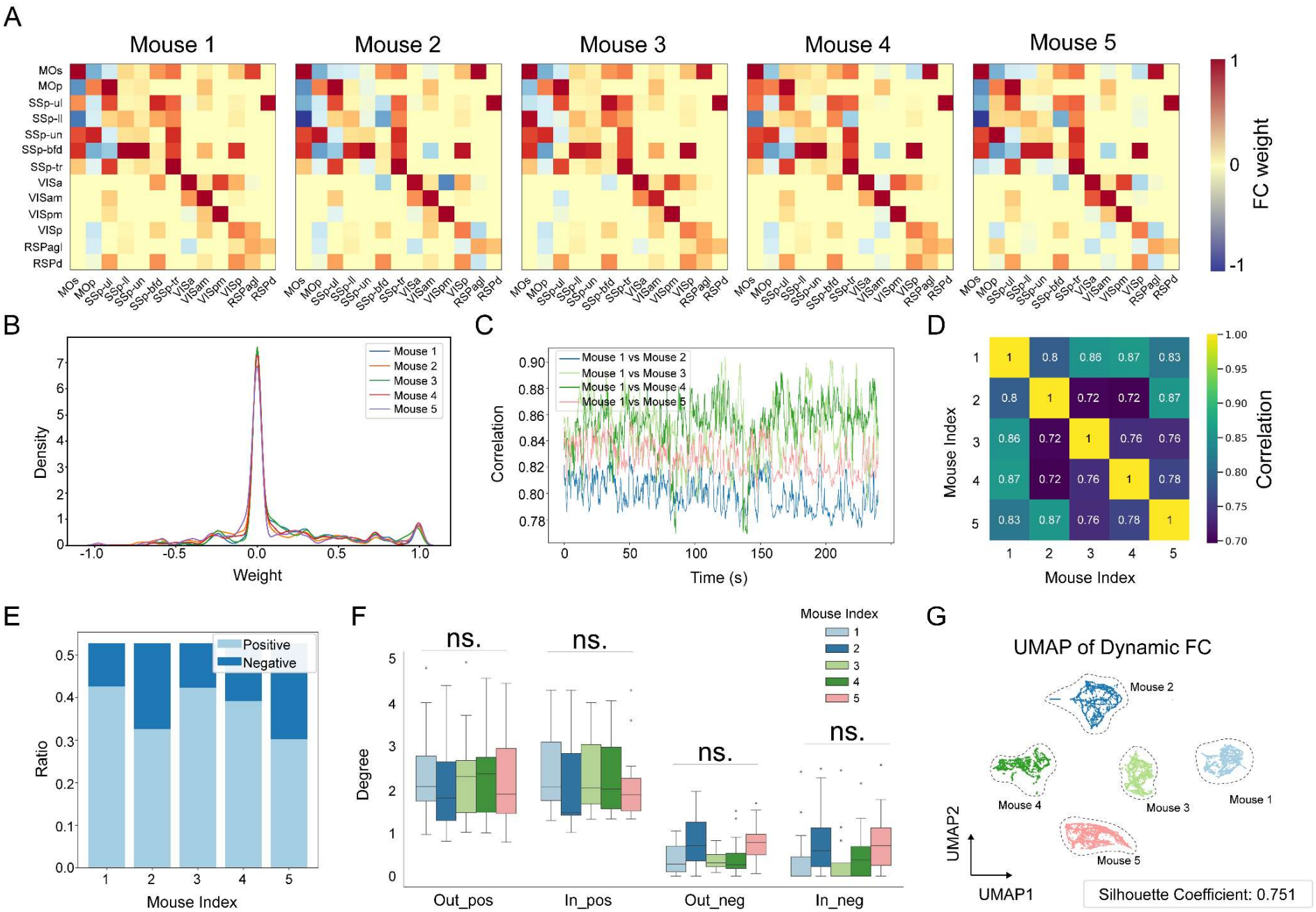
Cross-modality and individual-scale application of NEXUS. **A**. Functional connectivity matrices among 13 cortical regions during the spontaneous exploration state from five mice. **B**. Distribution of functional connection weights across individual animals. **C**. Temporal evolution of the correlation between the functional connectivity matrices of Mouse 2–5 and that of Mouse 1. **D**. Heatmap of pairwise correlations of the average functional connectivity matrices across the five mice. **E**. Proportion of positive and negative functional interactions across individuals. **F**. Distributions of positive out-degree (Out_pos), positive in-degree (In_pos), negative out-degree (Out_neg), and negative in-degree (In_neg) across mice. Overall differences among mice were assessed using the Kruskal-Wallis test. ns, not significant (P ≥ 0.05). **G**. UMAP projection of dynamic functional connectivity matrices from all five mice, with each mouse represented by a distinct color.

The independently reconstructed connectomes showed a common average organization across animals. The distributions of FC weights were broadly similar across animals **(Fig. 6B)**. Pairwise correlations between the average FC matrices ranged from 0.72 to 0.87. Correlations of the time-resolved FC matrices from Mice 2–5 with those from Mouse 1 remained approximately 0.78–0.90 throughout the 240-s recording **(Fig. 6C, D)**. The proportions of positive and negative interactions and the distributions of regional connection strength were also similar across animals **(Fig. 6E, F)**. These results show that independently fitted connectomes showed consistent average network organization across the five recordings.

Despite the shared average organization, time-resolved connectomes showed clear recording-specific differences. UMAP projections separated the inferred connectivity patterns from the five mice, with a silhouette coefficient of 0.751 **(Fig. 6G)**. Bootstrap analysis supported the stability of UMAP-based separation, while permutation testing confirmed recording-dependent separation in PCA space **(Fig. S13, A, B)**. These findings demonstrate that NEXUS resolves both shared network organization and recording-specific variation across independently fitted datasets.

## Discussion

In this study, we developed NEXUS to reconstruct functional connectomes within a shared anatomical scaffold. This common reference space allows functional interactions to be compared across behavioral states. Structural constraints also improve network stability. However, it remains important to distinguish the effects of anatomical constraints from functional organization learned from neural activity. Comparisons with conventional FC estimators and alternative structural priors showed that the empirical anatomical scaffold supports reproducible network organization and task-associated regional reconfiguration. NEXUS integrates anatomical connectivity derived from single-neuron reconstructions with activity derived from pseudo-neuron recordings. These complementary data provide a basis for reconstructing regional functional networks within a common anatomical reference space. The moderate correspondence between reconstructions with and without cortical-layer information further indicates that NEXUS can accommodate different levels of anatomical detail. As more detailed structural priors and denser neural recordings become available, NEXUS may support functional connectome reconstruction at finer spatial scales.

The reproducibility analyses showed stronger agreement in overall FC weight and sign organization than in individual stage-dependent connection changes. One possible explanation is that differences between behavioral stages depend on two separately estimated networks and are therefore sensitive to variability in either estimate. Another possible explanation is that the self-supervised objective and anatomical constraints do not necessarily determine a unique set of functional connection weights. Models with comparable convergence may therefore yield different edge-level estimates, potentially contributing to the variability in individual connection changes. Uneven regional coverage across Neuropixels recordings may further limit the reliability of individual connections, particularly in incompletely sampled circuits. The relative contributions of these factors remain unclear. Nevertheless, the results indicate that network-level organization can be characterized more reliably than the precise changes in individual functional connections.

The application to calcium imaging further illustrates the flexibility of NEXUS across recording modalities and sampling scales. Neuropixels recordings provide a population-level representation assembled from sessions with heterogeneous regional coverage, whereas calcium imaging enables network reconstruction within individual animals. Applying the same anatomical framework to both settings provides a common basis for examining functional organization across datasets. However, differences between individual calcium imaging networks may reflect biological variability as well as differences in recording conditions and regional sampling. Further work is needed to establish the extent to which individual-specific network dynamics can be reliably distinguished from measurement-related variability.

Inferred edges primarily represent regional functional interactions, while their signed weights may also reflect aspects of underlying excitatory and inhibitory influences. Positive interactions predominated across behavioral stages, and regional sign reversals were associated with neurotransmitter-class diversity. Together, these observations suggest a hybrid functional interpretation. This interpretation combines activity-dependent coupling with aspects of circuit-level excitation and inhibition. At this scale, individual edge signs and magnitudes do not directly establish synaptic connectivity or causal influence. In addition, the current self-supervised formulation requires independent model fitting for each recording ensemble, and its ability to generalize to unseen recordings remains untested. More complete regional sampling and improved alignment across recordings may help establish the reliability of dynamic changes at finer network scales.

## Code availability

The NEXUS framework and all associated analysis scripts are publicly available on GitHub (https://github.com/ylx6266/NEXUS).

## Data availability

The International Brain Laboratory Brain Wide Map dataset is publicly available through the IBL data portal (https://www.internationalbrainlab.com). The MERFISH dataset used in this study is publicly available through the Allen Institute’s ABC Atlas data portal (https://alleninstitute.github.io/abc_atlas_access/descriptions/MERFISH-C57BL6J-638850.html). The reconstructed functional connectivity matrices, processed Neuropixels datasets (including pre-aggregation spike data and time-normalized regional activity traces), and calcium-imaging model outputs are temporarily hosted on Google Drive for peer review (https://drive.google.com/drive/folders/18jGqBYK-bTRpADzvFMqXyyHomkGdnBk5?usp=sharing). The original calcium-imaging data are available from the corresponding authors upon reasonable request. Permanent repository links for the shared processed datasets and model outputs will be provided upon publication.

## Acknowledgements

This project was supported by several grants awarded to H.P. H.P. is a New Cornerstone Investigator and a SANS Senior Investigator. We also gratefully acknowledge Feng Xiong for discussions. L.C. and C.G. were supported by National Key Research and Development Program of China (grant no. 2022YFC3400600 to L.C.) and the National Natural Science Foundation of China (grant nos. 82525105 and 32227802 to L.C.).

## Author Contribution

H.P. conceptualized and designed the study and supervised the entire project. Under the detailed guidance of H.P., L.Y. performed the analyses, conducted the biological interpretation, and wrote the manuscript. L.C. and C.G. contributed the calcium imaging data used in this study. H.P. and Y.W. also contributed to the revision and provided critical guidance on the manuscript.

## Declaration of Interests

The authors declare no competing interests.

## Methods

### Electrophysiological data source and preprocessing

The electrophysiological data used in this study were obtained from the Neuropixels dataset released by the International Brain Laboratory (IBL). This dataset integrates recordings collected across 12 laboratories worldwide, comprising a total of 459 sessions. Spike sorting was performed by the IBL using an improved version of Kilosort (Pachitariu et al., 2016), which initially yielded 621,733 units, including multi-unit activity. Following stringent quality control procedures, 75,708 well-isolated single units (pseudo-neurons) were retained in the source dataset, covering the left forebrain and right hindbrain of the mouse brain (International Brain Laboratory et al., 2025).

In each trial, neural activity was categorized according to predefined behavioral stages. Stage durations varied across trials. We therefore linearly normalized spike times within each stage to a common relative time axis from 0 to 1. Each normalized stage was subsequently divided into 1,000 equal-width bins. For each brain region, spikes from all retained pseudo-neurons and trials were aggregated, and the number of spikes within each bin was counted to produce a regional population spike-count trace. Consequently, each trace illustrates the temporal distribution of regional population spiking activity throughout the normalized duration of a behavioral stage. Both correct and incorrect trials were combined when constructing the stage-wise population traces. The resulting regional activity traces represent trial-aggregated population activity along a normalized behavioral-stage time axis. Accordingly, the inferred temporal connectivity patterns describe within-stage variation in these aggregated signals.

### Calcium imaging data acquisition and preprocessing

Calcium imaging experiments were conducted in five mice in parallel using an identical behavioral training paradigm. Transgenic mice were generated by crossing Rasgrf2-2A-dCre mice (JAX 022864) with Ai148 (TIT2L-GC6f-ICL-tTA2)-D mice (JAX 030328), enabling Cre-dependent expression of GCaMP6f. At approximately 7 weeks of age, trimethoprim (TMP; 50 mg/kg, i.p.) was administered to induce GCaMP6f expression in layer 2/3 cortical neurons. Cranial-window implantation was performed about 1 week later. Following a 3-week recovery period, a COMET baseplate was attached, and mice were given an additional ~1 week for recovery and habituation before behavioral testing. Animals were therefore typically 13–14 weeks old at the time of experiments and weighed approximately 25–30 g. Mice equipped with a head-mounted miniaturized microscope were placed in an 18 × 18 × 30 cm fear-conditioning chamber with a 16-rod stainless-steel grid floor. Behavior was monitored from above using an ACT-100A camera (Coulbourn Instruments). Only the initial 4-min spontaneous exploration period before conditioning was used in the present study. Calcium recordings were first cleaned to suppress salt-like artifacts caused by defective CMOS pixels and then corrected for motion using non-rigid NoRMCorre (Pnevmatikakis and Giovannucci, 2017). The corrected movies were denoised with SN2N (Qu et al., 2024), followed by CaImAn-based extraction (Giovannucci et al., 2019) of neuronal footprints and calcium activity. Brain-region annotation was performed with reference to the Allen Mouse Brain Atlas (http://www.brain-map.org).

All animal procedures associated with these recordings were approved by the Institutional Animal Care and Use Committees at Tsinghua University and Peking University, as reported in the original study (Guo et al., 2026).

### The framework of NEXUS

NEXUS was formulated as a transductive self-supervised framework for reconstructing latent, time-resolved functional interaction graphs within a complete analyzed neural activity time series. Given multivariate regional signals **X** = {*x*_1_, …, *x*_N_} and an anatomical connectivity prior ***S***, recording-conditioned model parameters and dynamic adjacency matrices were jointly estimated from the analyzed dataset. The input sequence was segmented into overlapping temporal windows to exploit local temporal continuity. Model fitting and graph reconstruction incorporated information across the complete analyzed time series.

Within each window, historical activity was used to estimate a short subsequent activity segment. This local prediction task served exclusively as an internal temporal self-supervision signal, requiring the reconstructed graph to retain temporally informative interregional relationships. It was not designed to estimate out-of-dataset forecasting performance or to learn a fixed inductive mapping for direct application to unseen recordings. Each new recording, animal or recording ensemble is therefore analyzed through an independent fitting and graph-reconstruction procedure. The validation set was used for model selection within the analyzed recording.

### Temporal feature encoding

For each brain region ***i***, the temporal evolution of its activity within a window was encoded using a multi-layer LSTM (Hochreiter and Schmidhuber, 1997):

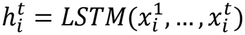

where 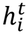 represents the latent temporal state of region ***i*** at time step ***t***. In parallel, each region was assigned a learnable node embedding:

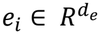

to encode time-invariant regional identity. The temporal representation was projected into the embedding space and integrated with node identity through a gated fusion mechanism:

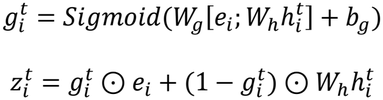

where *W*_*h*_ is a learnable projection matrix, and *W*_*g*_ and *b*_*g*_ are the learnable gating weight matrix and bias, respectively. The operators [;] and ⊙ denote concatenation of the regional embedding and projected temporal features along the feature dimension, and element-wise multiplication, respectively. The sigmoid-activated gate 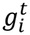 balances the contributions of the regional embedding and temporal representation, with higher values favoring the former and lower values favoring the latter. The resulting 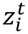 is the fused node representation used for graph construction.

### Dynamic graph inference module

At each time point ***t***, NEXUS inferred a weighted adjacency matrix:

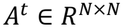

representing time-varying interactions between brain regions. Each inferred edge represents a latent functional interaction between two brain regions within the anatomical scaffold. Its value reflects the strength and sign of this regional interaction.

The dynamic adjacency was derived from two complementary components. First, a feature similarity matrix was calculated from pairwise interactions:

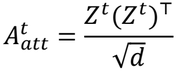

where 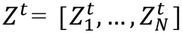 denotes the fused node representations and *d* is the feature dimension. A similarity-based interaction matrix was first derived from pairwise inner products between dynamic regional representations. This activity-dependent component captured the time-varying functional affinity between region pairs. It was then integrated with the directed structural connectome to construct anatomically constrained dynamic functional graphs.

To capture additional node-specific interactions, each fused node representation was first adjusted using a learnable region-specific weight vector, while retaining the original representation through a residual connection. Pairwise inner products of the resulting representations were then used to construct an interaction matrix:

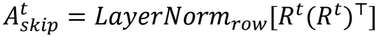

where *R*^*t*^ contains the transformed node representations. Layer normalization was applied separately to each row, allowing the interaction matrix to become asymmetric because each region’s interaction scores were normalized relative to its own distribution.

The initial dynamic graph was obtained as:

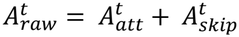

### Incorporation of structural connectome prior

To reduce potential scale differences arising from neuronal sampling depth, the structural connectome was independently min–max normalized to [0, 1] for each target-region column. The structural connectome ***S*** was incorporated as a biological constraint:

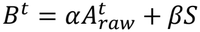

where *α* and *β* are learnable scaling parameters.

The resulting adjacency matrix was passed through a hyperbolic tangent function:

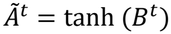

and constrained by anatomical connectivity magnitude:

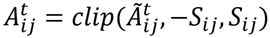

where *clip*() constrains each inferred interaction weight to the interval [-*S*_*ij*_, *S*_*ij*_]. This operation preserves the directed anatomical edge support while allowing functional interaction weights to vary in sign and magnitude.

The scaled inner-product similarity term was symmetric at inference, whereas the row-wise normalized residual interaction component was not constrained to be symmetric. The directed structural connectome defined the candidate edge support and retained its directionality in the inferred adjacency matrix. The resulting asymmetric weights represent direction-indexed functional interactions within this anatomical scaffold. Thus, the structural connectome defines where an interaction can occur, whereas NEXUS estimates how strongly that pathway is functionally engaged.

### Graph-based temporal representation learning

The inferred dynamic graph was subsequently used for graph message passing. At each time point:

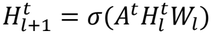

where 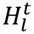 denotes node representations at graph convolution layer *l* and time point *t*; *A*^*t*^ is the corresponding dynamic adjacency matrix, *W*_*l*_ is the learnable weight matrix of layer *l*; *σ* denotes the ReLU activation function. Each target region aggregated features from its source regions using the corresponding incoming connection weights, followed by a learnable linear transformation and nonlinear activation. This operation provided graph-informed node representations for downstream activity prediction. Two graph convolution (Kipf and Welling, 2016) layers were applied sequentially using the same adjacency matrix at each time point. Only the graph-enhanced representation at the final time point of each input window was used for subsequent activity prediction.

The final graph-enhanced representation was passed to a short-horizon activity-estimation head that provided temporal self-supervision for latent graph reconstruction:

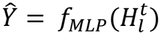

where *f*_*MLP*_ denotes the prediction head. This estimation head was used to constrain the temporal informativeness of the reconstructed graph and was not treated as an independent forecasting endpoint.

### Temporal self-supervision and structural regularization

To provide temporal self-supervision, NEXUS minimized the mean squared error between predicted and observed regional activity over the subsequent 10 time bins:

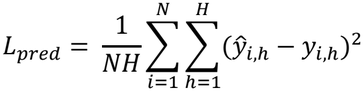

Where *N* is the number of brain regions, *H* = 10 is the prediction horizon, and *ŷ* and *y* denote predicted and observed regional activity, respectively. The loss was averaged across samples within each training batch.

When a structural prior was provided, an additional consistency loss penalized deviations between the empirical structural connectivity and the absolute value of the mean inferred functional connectivity:

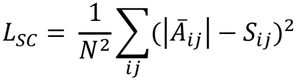

where the mean inferred adjacency matrix *Ā* was calculated across samples and time points within each training batch, with the absolute value taken after averaging.

The final optimization objective was:

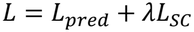

where **λ** controls the strength of anatomical regularization. *L*_*pred*_ constrains within-dataset graph reconstruction and should not be interpreted as an estimate of inductive forecasting or cross-dataset generalization performance. Validation loss was calculated using activity-estimation MSE alone. It was used to adjust the learning rate, select the best model and determine early stopping.

### Dynamic connectome reconstruction

Following model training, the checkpoint with the lowest validation loss was loaded for full-recording inference. The trained model was applied to the complete observed neural recording using overlapping sliding windows of length *L* and a stride of one time point. For each window, the model generated *L* dynamic adjacency matrices, one for each time point in the input window. These matrices were obtained from the time-specific LSTM hidden representations and the graph-learning module, independently of whether the window had a corresponding future activity target.

Because adjacent windows overlapped, a given time point could receive multiple graph estimates from different windows. These estimates were aligned to their corresponding time points in the original recording and averaged to obtain the final adjacency matrix

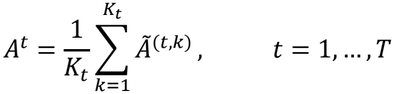

where *T* is the total number of time points in the recording, *Ã*^(*t,k*)^ denotes the graph estimate for time point *t* obtained from the *k*-th window covering that time point, and *K*_*t*_ is the number of windows covering time point *t*. This procedure yielded *T* time-resolved functional connectivity matrices for the complete recording.

For the final time point *T*, only the last sliding window, containing the observed neural activity from time points *T* − *L* + 1 to *T*, contributed a graph estimate. The trained model processed this window using the selected checkpoint, and the LSTM hidden representation at its final time point, which incorporated temporal information from the entire input window, was used by the graph-learning module to generate the final graph estimate. Consequently, the final adjacency matrix was obtained directly from this estimate, without averaging across multiple windows.

Importantly, the prediction head was trained to predict future neural activity, whereas dynamic functional connectivity was reconstructed from the observed recording using the trained model. Thus, the final window did not require a future activity target to generate its graph, and no future functional connectivity matrices were directly predicted.

### Assessment of reconstruction consistency across NEXUS hyperparameters

To assess the robustness of the NEXUS framework with respect to model hyperparameters, three key parameters were systematically varied: batch size (bs), dropout rate (dp), and structural constraint weight (sw). Batch size controlled the number of training samples used in each optimization step. The dropout rate controlled regularization in the temporal encoder, graph-learning module, graph-convolution layers, and output network. The structural constraint weight controlled the contribution of the structural-connectome constraint to the total training loss. Four values were selected for each parameter, with bs ∈ (8, 16, 32, 64), dp ∈ (0.1, 0.3, 0.6, 0.8), and sw ∈ (0.1, 0.5, 0.7, 1.0).

Independent training experiments were conducted for all 64 parameter combinations in each behavioral stage. Each experiment produced a dynamic functional network, which was averaged across time to obtain one FC matrix. Each brain region’s activity trace was standardized independently using its own mean and standard deviation across time points. The model used a two-layer LSTM with a hidden dimension of 32, learnable regional embeddings of dimension 10, and two graph convolution layers. Each input window contained 50 time bins, with the subsequent 10 bins used for temporal self-supervision. Overlapping windows were divided chronologically into training (80%) and validation (20%) sets. Models were trained using the Adam optimizer with an initial learning rate of 1 × 10^-3^ and no weight decay, for up to 300 epochs. The learning rate was reduced by half after 10 epochs without validation improvement, with a cooldown of 20 epochs. Gradient clipping was applied with a maximum norm of 0.5, and early stopping was triggered after 20 epochs without improvement. All experiments used a random seed of 42. The best model was selected based on validation mean squared error.

Convergence was evaluated using the validation-loss trajectory. Validation losses were normalized by the mean of the first five epochs, and the convergence score was defined as one minus the normalized area under the loss curve. Higher scores indicated lower normalized validation losses over training. Graph consistency was measured using a signed weighted Jaccard similarity. Positive and negative edges were compared separately after removing weights with an absolute value ≤0.01, and the two similarity values were averaged.

For each configuration, the mean consistency score was its average similarity with all other configurations from the same stage.

For each stage, only configurations with a positive convergence score were ranked. Convergence and consistency were ranked separately, with higher values receiving better ranks. The two ranks were then summed. The configuration with the lowest total rank was defined as Top1-ranked, and the configuration with the second-lowest total rank was defined as Top2-ranked. Ties were resolved by prioritizing the configuration with the better convergence rank.

### Network construction

Dynamic brain networks were represented as a series of weighted adjacency matrices:

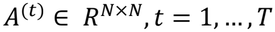

where *N* denotes the number of brain regions (nodes), and 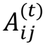 represents the connection weight from region ***i*** to region ***j*** at time point ***t***.

To obtain a time-averaged representation of network connectivity, the adjacency matrices were averaged across all time points:

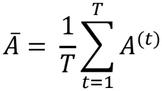

### Signed Strength Centrality (SSC)

Signed Strength Centrality (SSC) was calculated to quantify the functional importance of each brain region while accounting for connection direction, magnitude, and sign. SSC was calculated based on an established asymmetric signed-strength formulation for functional brain networks (Rubinov and Sporns, 2011). To accommodate network directionality, incoming and outgoing centralities were calculated separately and then averaged. For each region, positive and negative connection strengths were calculated separately for incoming and outgoing connections. Positive strength was defined as the sum of positive connection weights, whereas negative strength was defined as the sum of the absolute values of negative connection weights. Self-connections were excluded, and connection strengths were averaged across time and normalized by the number of other regions (*N* − 1).

For each direction (incoming or outgoing), signed strength centrality was calculated using:

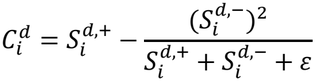

where the normalized positive and negative connection strengths were combined using an asymmetric weighting scheme. A small constant (ε = 10^-9^) was added to the denominator for numerical stability.

The final SSC of each region was obtained by averaging its incoming and outgoing centralities, as shown below:

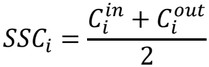

This measure incorporates both positive and negative functional connections while assigning a strength-dependent contribution to negative weights, rather than allowing them to directly cancel positive weights.

### Comparison with conventional functional connectivity methods

We compared NEXUS with four conventional functional connectivity (FC) methods: Pearson correlation (Pearson, 1895), Spearman correlation (Spearman, 1904), Ledoit–Wolf regularized partial correlation (Partial-LW) (Ledoit and Wolf, 2004), and normalized mutual information (MutualInfo) (Shannon, 1948; Vinh et al., 2010). All methods used the same brain regions and regional population activity signals. Pearson FC was calculated from the original activity traces, and Spearman FC from rank-transformed traces. Partial-LW FC was derived from the Ledoit–Wolf regularized precision matrix. For mutual information, the same number of time points was used for all three stages. This number was set to the smaller of 100,000 and the length of the shortest stage. Zero values were treated as a separate state, while nonzero values were discretized using common quantile boundaries derived from all three stages. Normalized mutual information was then calculated for each region pair. NEXUS FC matrices were obtained by averaging the inferred dynamic graphs across time.

#### Cross-stage FC similarity

Similarity was calculated for Stage I–II, Stage I–III, and Stage II–III using the Pearson correlation between corresponding FC weights. For the conventional symmetric FC matrices, all off-diagonal upper-triangular region pairs were included. NEXUS produced directed and structurally constrained networks, so all non-diagonal directed edges present in at least one of the two compared stages were included. Similarity was therefore calculated within the edge space defined by each method.

#### Strong-edge preservation

Edge strength was defined as the absolute FC weight. Conventional FC matrices were symmetric. For NEXUS, the two directed weights of each region pair were converted to a single undirected value by taking the mean of their absolute weights. The strongest 2.5%, 5%, 7.5%, or 10% of all possible undirected region pairs were then retained. Edge preservation was measured as the percentage of selected edges shared between two stages.

For conventional FC methods, the expected overlap by chance was equal to the retained edge percentage. NEXUS edges were restricted to region pairs supported by the structural connectome, so its chance level was adjusted according to the fraction of structurally connected region pairs. The observed overlap was then corrected relative to this chance level. A value of 0% indicates chance-level preservation, 100% indicates complete preservation, and negative values indicate less overlap than expected by chance.

In the main analysis **(Fig. 3C–D)**, the strongest connections were selected as a percentage of all possible region pairs. For the SC-matched analysis **(Fig. S6)**, conventional FC matrices were first masked using the SC, and the strongest connections were selected as a percentage of anatomically connected region pairs for all methods, including NEXUS. In both analyses, directed NEXUS weights were converted to undirected connection strengths by averaging their absolute values.

#### Community preservation

FC matrices were converted to non-negative undirected edge-strength matrices using absolute weights. For NEXUS, the two directed weights of each region pair were averaged as above. The strongest 5%, 7.5%, 10%, 12.5%, or 15% of all possible undirected region pairs were retained. Louvain community detection (Blondel et al., 2008) was run 50 times with different random seeds, and the partition with the highest modularity was kept. Community similarity between stages was measured using adjusted mutual information (AMI) (Vinh et al., 2010).

#### Concentration of cross-stage FC changes

For each stage pair, we calculated the absolute change in each corresponding FC edge. Edges were ranked by change magnitude, and we measured the fraction of the total absolute network change contributed by the top 5% most changed edges. The same edge definitions used for cross-stage FC similarity were applied here. Conventional methods used all off-diagonal upper-triangular region pairs, whereas NEXUS used directed non-diagonal edges present in at least one of the two compared stages. Larger values indicate that cross-stage changes were concentrated in a smaller subset of connections.

#### Anatomical support of strong FC edges

A region pair was considered structurally supported if at least one direction contained a nonzero structural connection. For each conventional FC method, we calculated the percentage of the strongest 5% of undirected FC edges that were structurally supported. NEXUS connections were anatomically constrained by construction and therefore had 100% structural support. This value reflects the model design rather than an independent validation result. The overall fraction of structurally connected region pairs was also reported as the background level.

#### Split-half reproducibility analysis

For split-half reproducibility analysis, pseudo-neurons were obtained using the IBL bwm_units() function with default filtering criteria. These criteria included a minimum of three valid error trials per session, a unit quality-control label of at least 1, and at least five pseudo-neurons per brain region per session across a minimum of two sessions. The resulting dataset comprised 62,990 pseudo-neurons from 454 recording sessions and 690 probe insertions.

Recording sessions were randomly divided into two non-overlapping subsets (a and b) of approximately equal size. For each brain region, spike-count imbalance between subsets was calculated as:

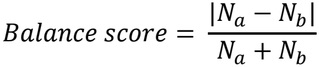

where *N*_a_ and *N*_b_ denote the total spike counts in each subset. The imbalance scores were averaged across the three behavioral stages, and regions with a mean score greater than 0.25 were excluded. NEXUS was trained independently on each subset using the stage-specific Top1-ranked hyperparameters. This procedure was repeated with five random seeds (12, 22, 32, 42 and 52), retaining 32, 32, 31, 30 and 36 regions, respectively. Only regions shared across both subsets and all three stages were included. All comparisons used SC-supported directed edges, excluding self-connections.

#### FC reproducibility

Dynamic FC matrices were averaged across time for each stage and subset. Pearson and Spearman correlations were calculated between corresponding signed FC weights in subsets A and B. Sign agreement was defined as the percentage of edges with matching signs, excluding zero-weight edges. Chance agreement was calculated from the proportions of positive and negative edges in each subset.

#### Strong-edge preservation

For each subset, the strongest 2.5%, 5%, 10%, and 15% of SC-supported directed edges were selected based on absolute FC weights. The fraction of shared strong edges was calculated for Stage II−I, III−I and III−II. Chance-corrected preservation was defined as 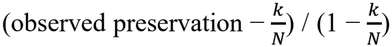, where *k* is the number of selected edges and *N* is the total number of eligible SC-supported edges.

#### Reproducibility of stage-dependent changes

Signed FC changes were calculated as later-stage FC minus earlier-stage FC. The top 10%, 20% and 30% of edges with the largest absolute changes were selected from subset-a and evaluated in subset-b, and vice versa. Change-direction agreement was the fraction of selected edges with matching change signs. Chance agreement was estimated from the sign proportions among selected edges in the discovery subset and all eligible edges in the validation subset, including zeros. Direction consistency was corrected using (observed − chance) / (1 − chance). Change-magnitude reproducibility was measured as the mean absolute change of selected edges divided by that of the remaining edges in the validation subset.

Both evaluation directions were averaged within each seed. Results are reported as mean ± SD across five random splits.

### Construction of connectivity difference matrices

To compare network connectivity across different stages, dynamic adjacency matrices were first averaged across time to obtain a single mean connectivity matrix for each stage. Specifically, the resulting matrices

*Ā*_1_, *Ā*_2_, and *Ā*_3_ represent the time-averaged connectivity patterns for stage I, stage II, and stage III, respectively.

Pairwise difference matrices were then constructed by directly subtracting the mean adjacency matrices between stages. The difference matrices were defined as *Ā*_2_ − *Ā*_1_, *Ā*_3_ − *Ā*_1_, and *Ā*_3_ − *Ā*_2_, corresponding to comparisons between stage I vs. stage II, stage I vs. stage III, and stage II vs. stage III.

Each element of a difference matrix represents the signed change in the corresponding FC weight between two stages. Positive values indicate an increase in the signed weight in the later stage, whereas negative values indicate a decrease. No thresholding or sign transformation was applied, allowing both the magnitude and direction of connectivity changes to be preserved.

To visualize stage-related changes in brain connectivity, a difference network was constructed based on the connectivity difference matrix. Nodes in the network represent brain regions and are scaled and colored according to their hub-related scores, reflecting regional network importance. Edges correspond to region pairs exhibiting the strongest connectivity changes, with edge thickness proportional to the absolute magnitude of the change and edge color indicating the direction of change. A force-directed layout was applied to emphasize relationships among regions with prominent connectivity differences.

### Differential functional connectivity and Regional Reconfiguration Score (RRS) definition

Differential functional connectivity matrices were computed by taking pairwise differences between functional connectivity matrices across behavioral stages. For each brain region, a composite *Regional Reconfiguration Score (RRS)* was defined to quantify its importance within the differential network:

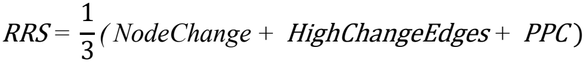

where *NodeChange* represents the sum of absolute changes in functional connectivity strength across all outgoing connections of a given region, *HighChangeEdges* denotes the number of outgoing connections whose magnitude of change exceeded the 95th percentile of the empirical change distribution, and *Path Participation Change (PPC)* measures the absolute between-stage difference in weighted shortest-path betweenness, calculated using absolute FC weights as path costs consistently across stages. Each component was independently normalized across brain regions using min–max scaling before being combined with equal weights to calculate the RRS.

### Shared high-ranking regions and connectivity changes

Regions were ranked by RRS separately for each stage comparison. For each top-k threshold (k = 5–90, limited by the number of available regions), we identified regions appearing among the top k in all three comparisons. The shared-region percentage was calculated as the number of shared regions divided by k. An independent-ranking reference was calculated as 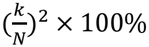, where N is the total number of regions. This reference represents the expected shared fraction under independent random selection of k regions across the three comparisons.

To examine connectivity changes among these shared regions, we selected their corresponding rows and columns from each stage-specific FC matrix. For each comparison, the absolute difference between the two FC matrices was calculated, and the mean absolute difference across all selected matrix entries was obtained. This analysis was performed for k = 5–30 using the same shared-region selection procedure, restricted to regions represented in the FC matrices.

### Functional characterization of highly reconfigured regions

Hub regions were ranked by RRS for Stage II−I, Stage III−I, and Stage III−II. Only regions present in all three rankings were included. For each comparison, the top (k) regions were selected, with (k) ranging from 5 to 30. Regions shared by all three top-k lists were excluded, leaving regions that were not consistently highly ranked across all three comparisons.

Two predefined functional sets were used. The Movement-related set (International Brain Laboratory et al., 2025; Steinmetz et al., 2019) included MOp, MOs, SSp-bfd, SSp-ll, SSp-tr, SSp-ul, SSp-un, SSs, VPM, VPL, PO, VAL, VM, CP, PRNr and VISrl (Catanese and Jaeger, 2021; Cregg et al., 2024; Rubio-Teves et al., 2024). These regions cover major cortical, thalamic, basal-ganglia, and brainstem areas involved in somatosensory processing and movement. The Feedback-related set was defined to represent processing of behavioral outcomes (Akam et al., 2021; Bernklau et al., 2024; Le et al., 2026; Schoenbaum et al., 2009). Reward feedback and noise punishment were not separated and were both treated as feedback-related outcomes (International Brain Laboratory et al., 2025). This set included VISC, GU, AIp, AId, AIv, VPMpc, VPLpc, CP, MD, ACAd, ACAv, ORBvl, ORBm, ORBl, MG, AUDp, AUDd, AUDv, AUDpo and CLA, covering gustatory, visceral, auditory, and higher-order outcome-related processing (Cao et al., 2025; Cechetto and Saper, 1987; Chen et al., 2011; Livneh et al., 2020; Romero et al., 2020; Schoenbaum et al., 2009; Taylor et al., 2021). These two sets were used as functional reference groups rather than exclusive classifications.

For each comparison and top-k threshold, we calculated the proportion of remaining regions belonging to each functional set. The hit-rate curves were integrated using the trapezoidal rule and divided by the evaluated top-k range to obtain the mean functional-set proportion across thresholds.

### Regional sign reconfiguration and neurotransmitter diversity

Spatial transcriptomic data were obtained from a MERFISH dataset comprising approximately 4 million cells from a single adult mouse brain, profiled with a 500-gene panel and mapped to the whole-brain mouse taxonomy (Yao et al., 2023). The original dataset provides eight neurotransmitter-related cell categories: GABAergic (GABA), glutamatergic (Glut), GABAergic–glycinergic (GABA-Glyc), cholinergic (Chol), dopaminergic (Dopa), noradrenergic (Nora), serotonergic (Sero), and glutamatergic–GABAergic (Glut-GABA).

#### Weighted sign-flip ratio

Regional sign reconfiguration was quantified using the weighted sign-flip ratio (WSFR). Time-averaged functional connectivity matrices were compared between stages I–II, I–III and II–III. For each region, sign-reversing connections were weighted by twice the smaller absolute connection weight across the two stages:

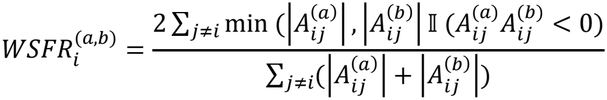

Here, *A* denotes the connection weight, *i* the source region, *j* the connected region, and *a* and *b* the two stages. The indicator *I*(·) equals 1 when the connection has opposite signs across stages and 0 otherwise. Self-connections were excluded, and zero-denominator cases were assigned zero. Higher WSFR indicates greater weighted sign reconfiguration. Comparisons without sign-reversing connections were excluded, and the maximum WSFR across the remaining comparisons was retained for each region.

#### Neurotransmitter diversity

Regional neurotransmitter abundances were grouped into three operational categories: excitatory (Glut), inhibitory (GABA and GABA-Glyc), and modulatory (Chol, Dopa, Nora, Sero and Glut-GABA). Abundances were summed within each category and divided by the combined abundance of all three categories to obtain their proportions. Neurotransmitter diversity was calculated using Shannon entropy:

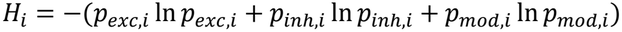

The three proportions represent the excitatory, inhibitory and modulatory categories, respectively. Zero-proportion terms contributed zero. Higher entropy indicates a more even distribution across the three categories.

#### Correlation and covariate adjustment

The association between regional WSFR and Shannon entropy was assessed using Spearman’s rank correlation. To account for differences in connection count, cell number and regional volume, each factor was examined separately by removing its linear relationship with both WSFR and entropy and correlating the resulting residuals. Connection count was defined as the number of connections present in both stages of the selected comparison. Regions with missing or non-finite values were excluded from the corresponding analysis. All tests were two-sided.

#### Bootstrap confidence intervals

Uncertainty in the unadjusted Spearman correlation was assessed using 5,000 bootstrap resamples. Regions were sampled with replacement, keeping their WSFR and entropy values paired. Each resample contained the original number of regions. Spearman’s correlation was recalculated for each resample, and the 2.5th and 97.5th percentiles defined the 95% confidence interval.

#### Leave-one-region-out analysis

Sensitivity to individual regions was assessed by omitting one region at a time and recalculating the unadjusted Spearman correlation using the remaining regions. The minimum and maximum coefficients across all omissions were reported to summarize the influence of individual regions.

### Construction of alternative structural priors

Four alternative structural priors were constructed to evaluate the contribution of the empirical SC. Random SC was generated by sampling connection weights independently from a uniform distribution between 0 and 1. Uniform-weight SC was constructed by assigning a constant weight of 0.5 to all entries, including the diagonal. Weight-preserved SC was constructed by randomly permuting interregional connection weights while maintaining their empirical distribution and connection density. Degree-preserved SC was generated through directed edge swaps that maintained the in-degree and out-degree of each region. Nonzero weights were subsequently shuffled to preserve their global distribution. The primary randomizations used a fixed seed of 12. To assess sensitivity to random seed selection, Random SC was additionally generated using five independent seeds (22, 32, 42, and 52).

### In-degree and out-degree

Based on the time-averaged adjacency matrix *Ā*, the functional weighting of anatomically defined outgoing and incoming pathways was quantified using out-degree and in-degree, respectively.

The out-degree of node *i* was defined as the sum of its outgoing connection weights:

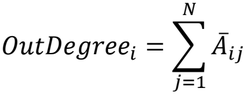

The in-degree of node *i* was defined as the sum of its incoming connection weights:

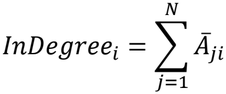

These measures summarize the total functional weight assigned to anatomically defined outgoing pathways from each region and incoming pathways to each region.

### UMAP of dynamic FC

Dynamic functional connectivity matrices were analyzed using uniform manifold approximation and projection (UMAP) (McInnes et al., 2018). For each mouse, time-resolved functional connectivity matrices inferred at each time point were flattened into one-dimensional vectors and concatenated across all time points and individuals. All vectors were standardized using z-score normalization prior to dimensionality reduction. UMAP was applied to project the high-dimensional connectivity vectors into a two-dimensional space with 40 nearest neighbors and a minimum distance of 0.05. The resulting embeddings were visualized with points colored by mouse identity. Separation between mice was quantified using the silhouette coefficient calculated in the two-dimensional UMAP space.

To assess the stability of recording-specific separation in the UMAP embedding, we performed 1,000 bootstrap iterations. In each iteration, 80% of the original observations were randomly sampled with replacement, and the silhouette coefficient was recalculated using the corresponding UMAP coordinates and mouse labels. The resulting distribution was compared with the silhouette coefficient obtained from the full dataset (0.751).

To further assess separation between recordings while reducing temporal dependence, each mouse’s recording was divided into 20 consecutive, approximately equal-length blocks. Functional connectivity matrices were averaged within each block and flattened into vectors, yielding 100 samples across five mice. These vectors were standardized and reduced to 20 principal components using principal component analysis (PCA). The observed silhouette coefficient was calculated in PCA space. Mouse labels were then randomly permuted 1,000 times while keeping the PCA coordinates fixed to generate a null distribution. The empirical P value was calculated as (1 + the number of permuted silhouette coefficients greater than or equal to the observed coefficient) / 1,001.

All analyses were performed using custom scripts implemented in Python. Visualization was performed using standard scientific plotting libraries. Schematic illustrations were adapted from SciDraw (https://scidraw.io) under the Creative Commons Attribution 4.0 International (CC BY 4.0) license. Attribution details for individual illustrations are provided in **Supplementary Note 1**.

## Supporting Information

**Figure S1.**
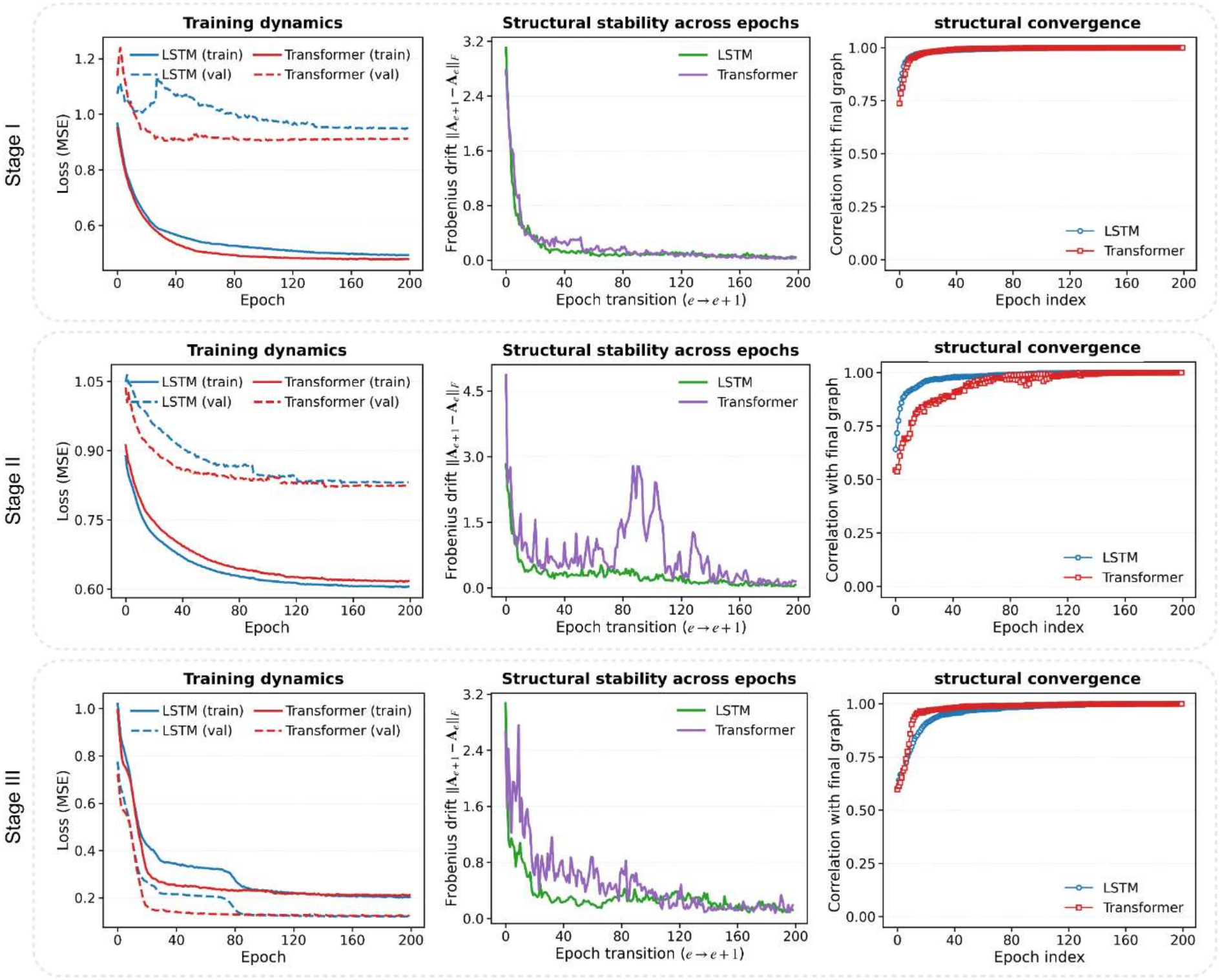
Comparison of LSTM and Transformer temporal encoders across Stage I–III states. For each stage, the left panel shows training and validation loss trajectories for the LSTM- and Transformer-based variants. The middle panel depicts epoch-to-epoch graph drift, quantified as the Frobenius norm of the difference between consecutive averaged adjacency matrices, reflecting structural fluctuations during optimization. The right panel illustrates training-wide graph stability, measured as the correlation between adjacency matrices obtained at each epoch and the final converged graph. Correlations were computed across all epochs to assess the degree of global structural convergence.

**Figure S2.**
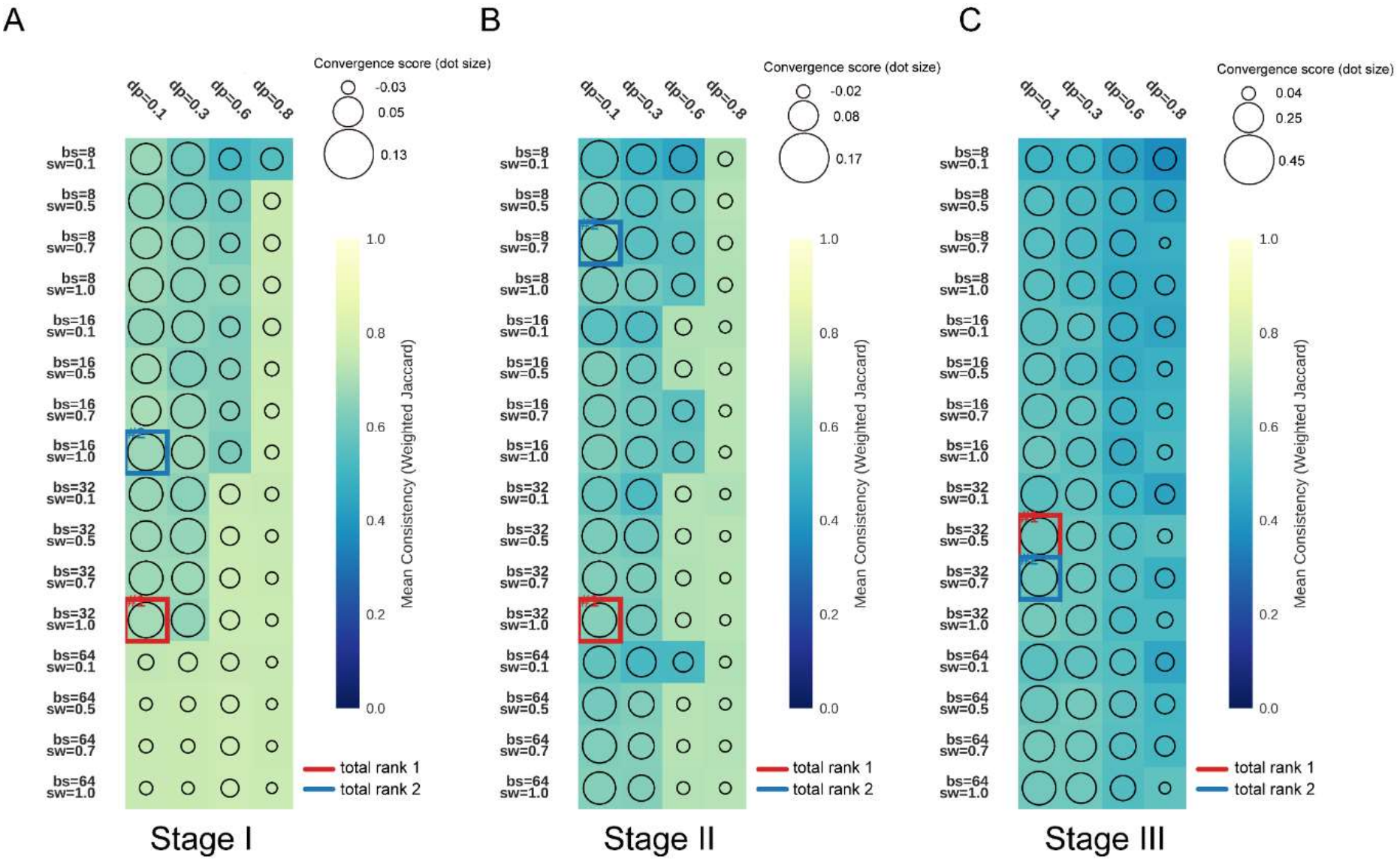
Consistency between functional connectomes without cortical layer information obtained under different hyperparameter configurations for Stages I–III. Hyperparameters included batch size (bs), dropout rate (dp), and structural constraint weight (sw). Batch size controlled the number of training samples used in each optimization step. The dropout rate controlled regularization in the temporal encoder, graph-learning module, graph-convolution layers, and output network. The structural constraint weight controlled the contribution of the structural-connectome constraint to the total training loss. For each configuration, consistency was calculated relative to the connectomes obtained from all other hyperparameter configurations. Heatmap colors represent mean consistency, whereas circle size reflects the degree of training convergence for each configuration. The top two hyperparameter settings were selected based on the smallest summed ranks of consistency and convergence score.

**Figure S3.**
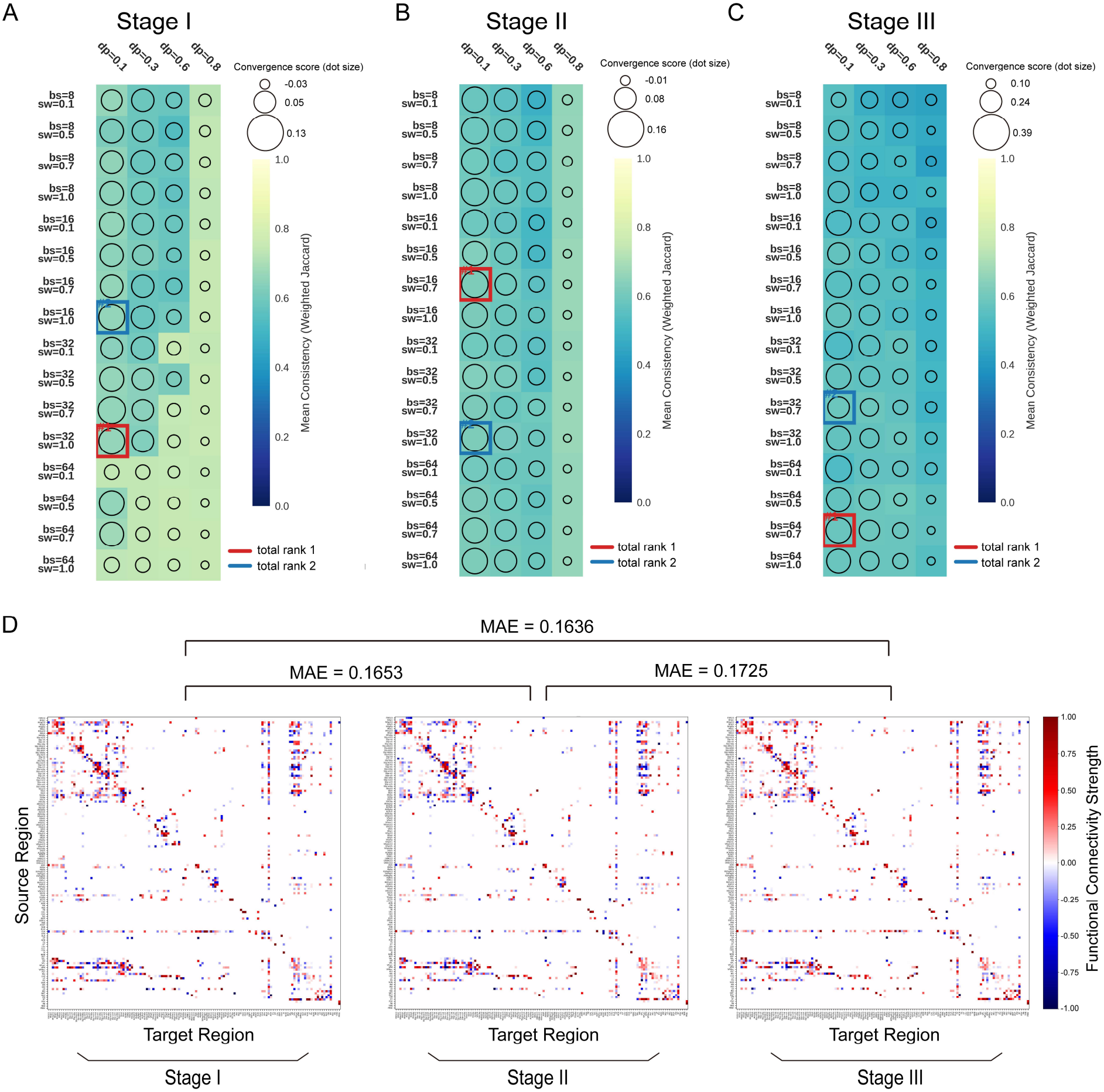
**A-C**. Consistency between functional connectomes with cortical layer information obtained under different hyperparameter configurations for Stages I–III. Hyperparameters included batch-size (bs), dropout-rate (dp), and structural constraint-weight (sw). Batch size controlled the number of training samples used in each optimization step. The dropout-rate controlled regularization in the temporal encoder, graph-learning module, graph-convolution layers, and output network. The structural constraint weight controlled the contribution of the structural-connectome constraint to the total training loss. For each configuration, consistency was calculated relative to the connectomes obtained from all other hyperparameter configurations. Heatmap colors represent mean consistency, whereas circle size reflects the degree of training convergence for each configuration. The top two hyperparameter settings were selected based on the smallest summed ranks of consistency and convergence score. **D**. Average functional connectomes with cortical layer information for Stage I–III, derived from the Top1-ranked hyperparameter group in each stage shown in **A-C**, with pairwise MAE values indicated.

**Figure S4.**
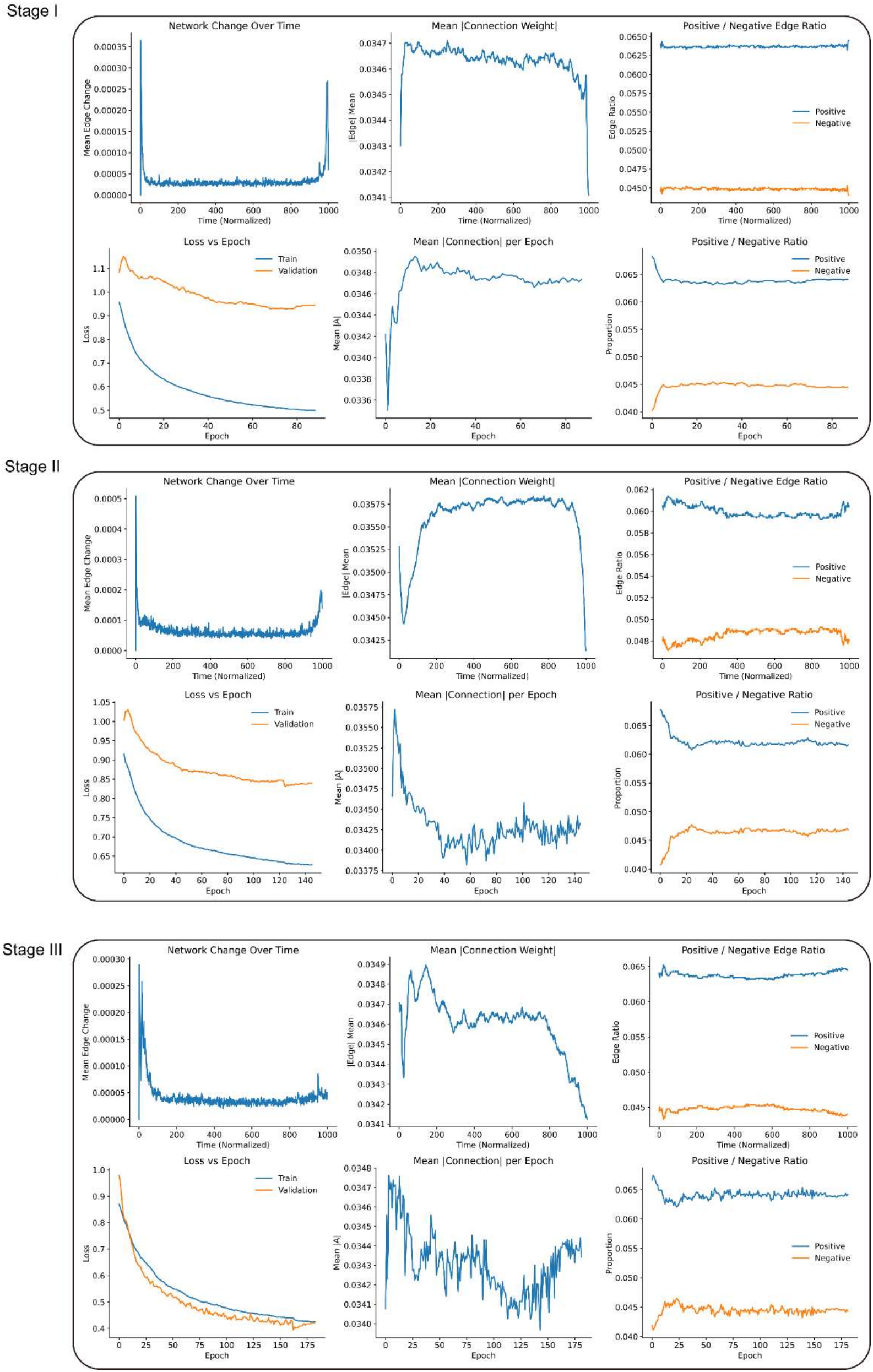
The three panels correspond to Stage I–III, respectively, and illustrate the evolution of training-related parameters and observed network metrics without cortical-layer information, using the Top1-ranked hyperparameter configuration. Each panel includes: (i) temporal profile of mean edge-wise change across aligned time points; (ii) temporal changes in average connection strength; (iii) temporal changes in the proportions of positive and negative connections; (iv) training and validation loss as a function of training epoch; (v) changes in average connection strength across epochs; and (vi) changes in the proportions of positive and negative connections across epochs.

**Figure S5.**
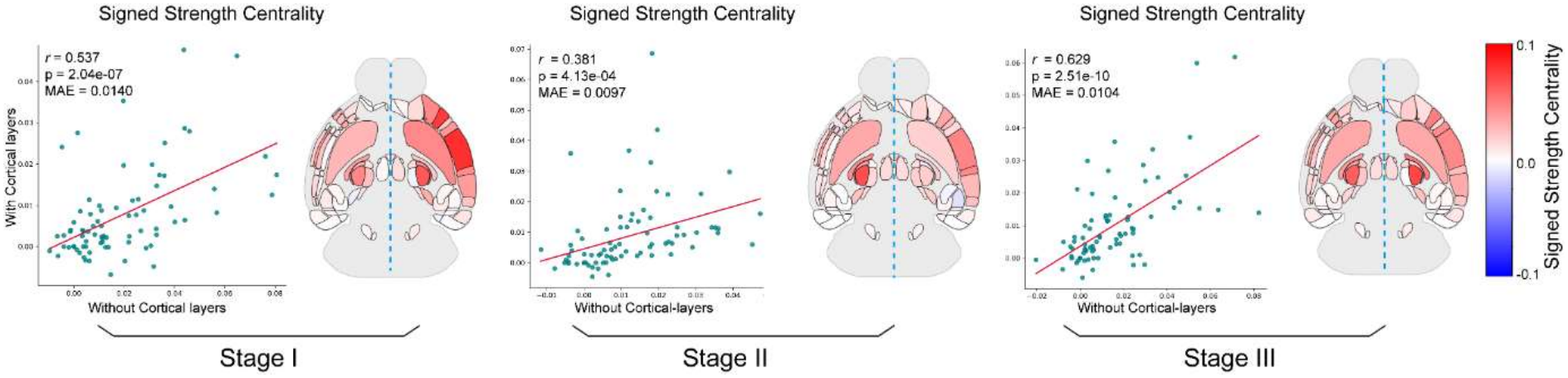
Linear correlation between signed strength centrality (SSC) computed from connectomes without cortical-layer information versus that computed with cortical-layer information, based on Top2-ranked hyperparameter group in each stage. **r** indicates the correlation coefficient, **p** denotes statistical significance, and **MAE** represents the mean absolute error. SSC values for each region are mapped onto the brain ML–AP plane as heatmaps (left hemisphere: with cortical-layer information; right hemisphere: without cortical-layer information).

**Figure S6.**
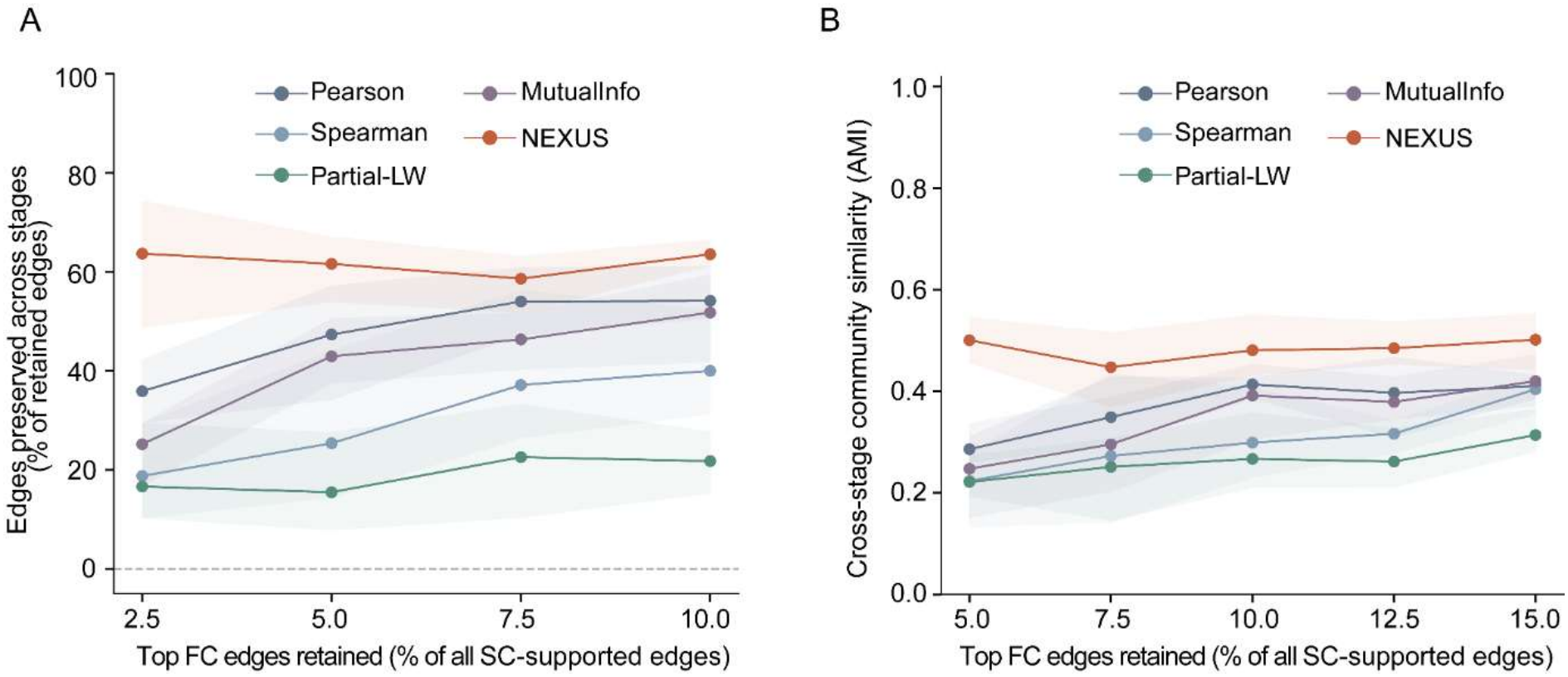
Cross-stage network preservation after matching anatomical edge support across methods. Conventional functional-connectivity estimates were masked using the binary structural-connectome (SC) support so that all methods were evaluated within the same anatomically admissible edge space as NEXUS. **A**. Chance-corrected preservation of the strongest SC-supported connections across behavioral stages after retaining the top 2.5–10% of candidate edges. **B**. Cross-stage preservation of mesoscale community organization, quantified by adjusted mutual information (AMI), after retaining the strongest 5–15% of SC-supported edges and applying Louvain community detection. Lines indicate the mean across the three pairwise stage comparisons (Stage I–II, Stage I–III, and Stage II–III), and shaded regions indicate the corresponding range.

**Figure S7.**
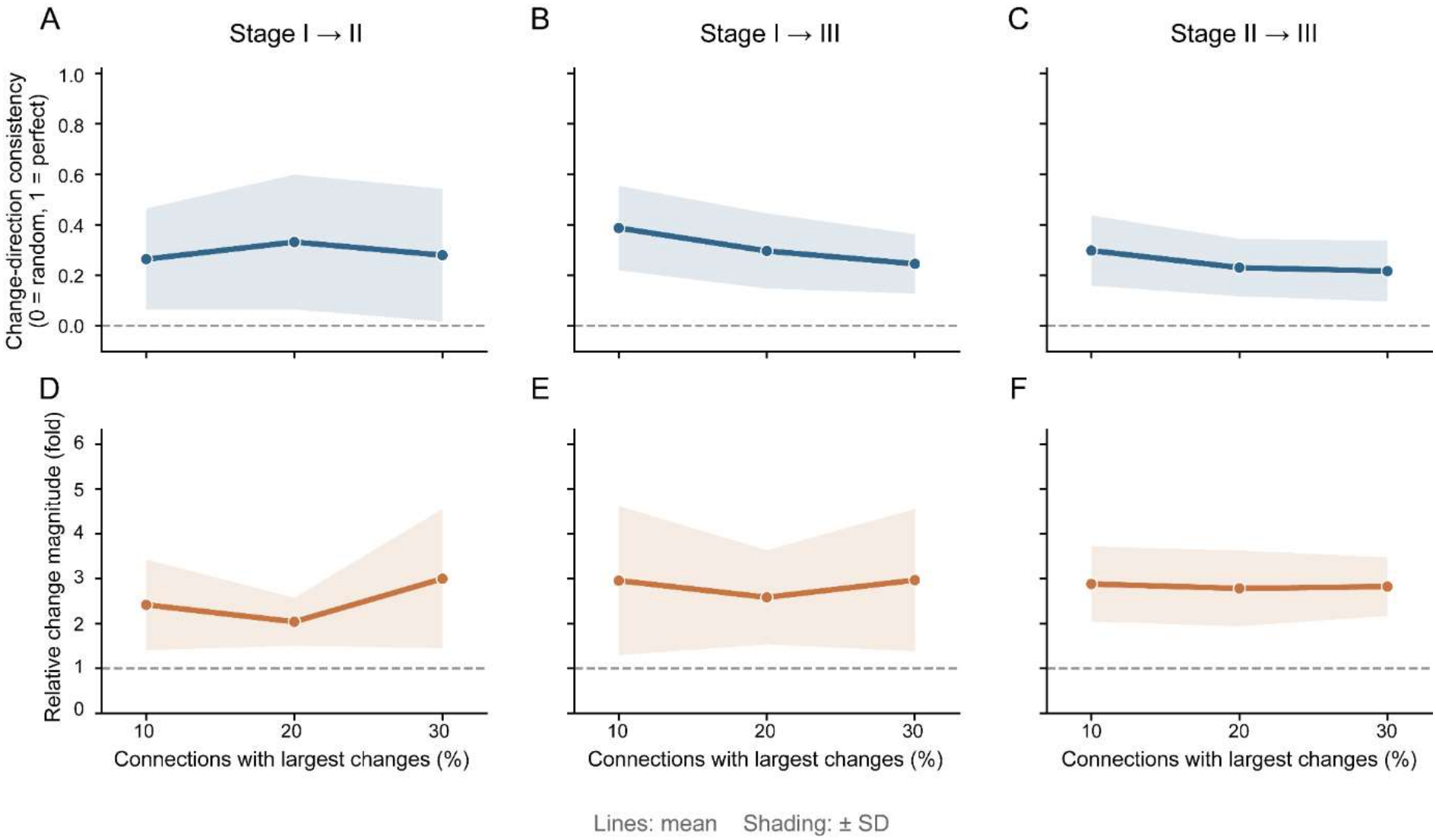
Reproducibility of stage-dependent FC changes across independent data subsets. NEXUS was trained separately on two non-overlapping session subsets in five random splits. For each split, the connections with the largest FC changes (top 10%, 20%, and 30%) in one subset were selected and tested in the other. Results from both directions (A→B and B→A) were averaged. **A–C**. Consistency in the direction of FC changes across subsets, corrected for chance. Zero indicates chance-level agreement. **D–F**. Average change magnitude of selected connections relative to the remaining connections in the test subset. Values above one indicate larger changes in selected connections. All analyses used SC-supported directed connections. Lines show means across five independent splits, and shaded areas indicate ± SD.

**Figure S8.**
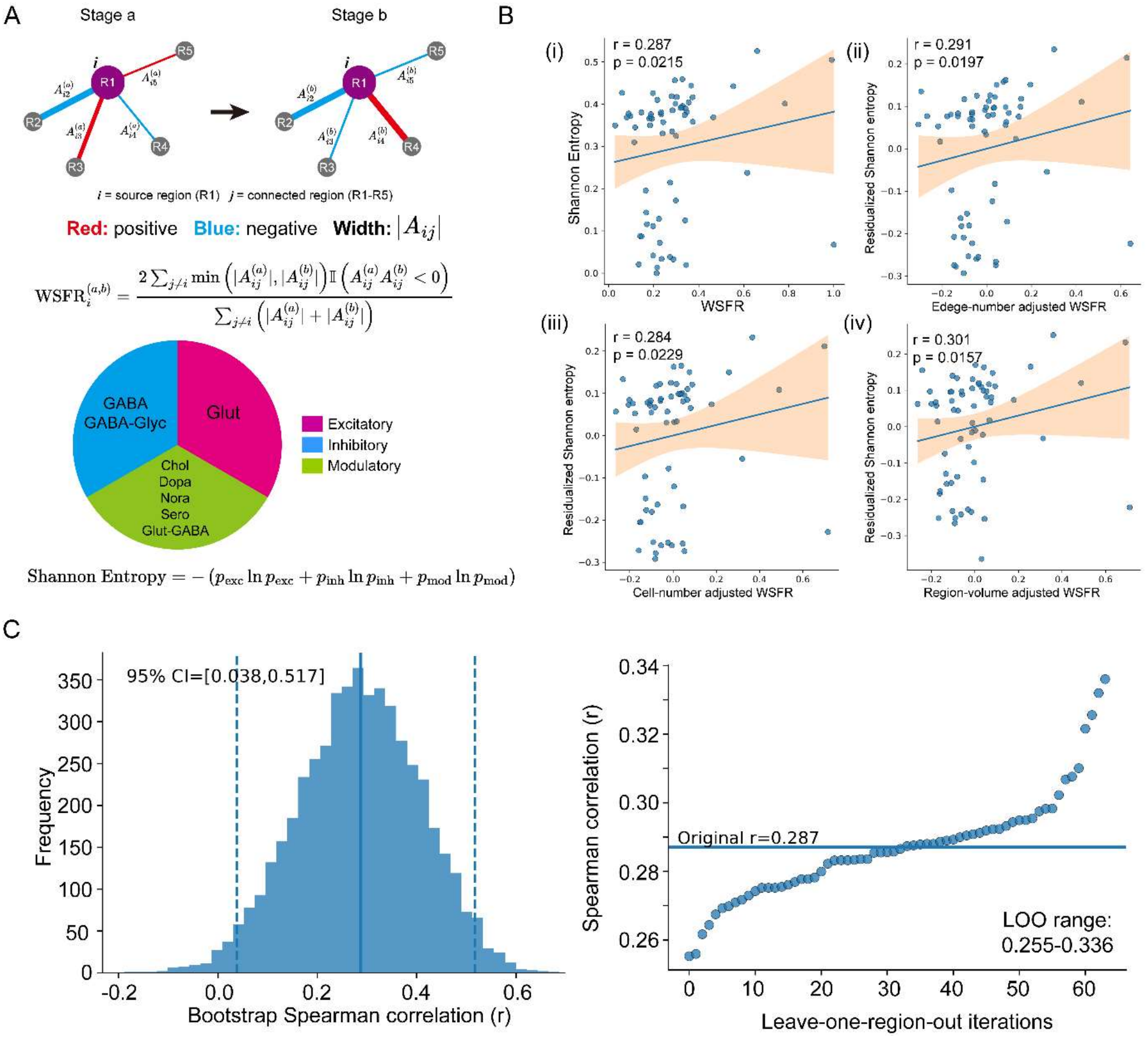
Association between regional functional connectivity sign reversals and neurotransmitter diversity. **A**. Schematic illustration of edges exhibiting sign reversals across the three stage comparisons (Stage II−I, Stage III−I, and Stage III−II), with Stage I → Stage II shown as a representative example. The weighted sign-flip rate (WSFR) quantifies these sign reversals for outgoing connections from each source region. Shannon entropy quantifies the diversity of excitatory, inhibitory, and modulatory neuronal classes within each region. WSFR was calculated separately for each stage comparison, and the maximum WSFR across the three comparisons was retained for each brain region for correlation analysis with regional Shannon entropy. **B**. (i) Direct correlation between WSFR and Shannon entropy. (ii–iv) Partial correlation analyses after controlling for potential regional scaling effects, including the total number of non-zero outgoing edges, the number of resident cells, and regional volume, respectively. For (ii–iv), residualized values after regressing out the corresponding covariate are plotted. Spearman correlation coefficients and two-sided P values are indicated. **C**. Bootstrap resampling (left panel) was performed by randomly resampling brain regions with replacement (5,000 iterations) to estimate the distribution and 95% confidence interval of the Spearman correlation coefficient. The observed correlation is indicated by the solid line, with dashed lines representing the 95% confidence interval. Leave-one-region-out jackknife analysis (right panel) quantifies the influence of individual brain regions on the correlation. Each point represents the Spearman correlation coefficient after removing one region. The original correlation and the range of jackknife estimates are indicated, demonstrating that the association is not driven by any single brain region.

**Figure S9.**
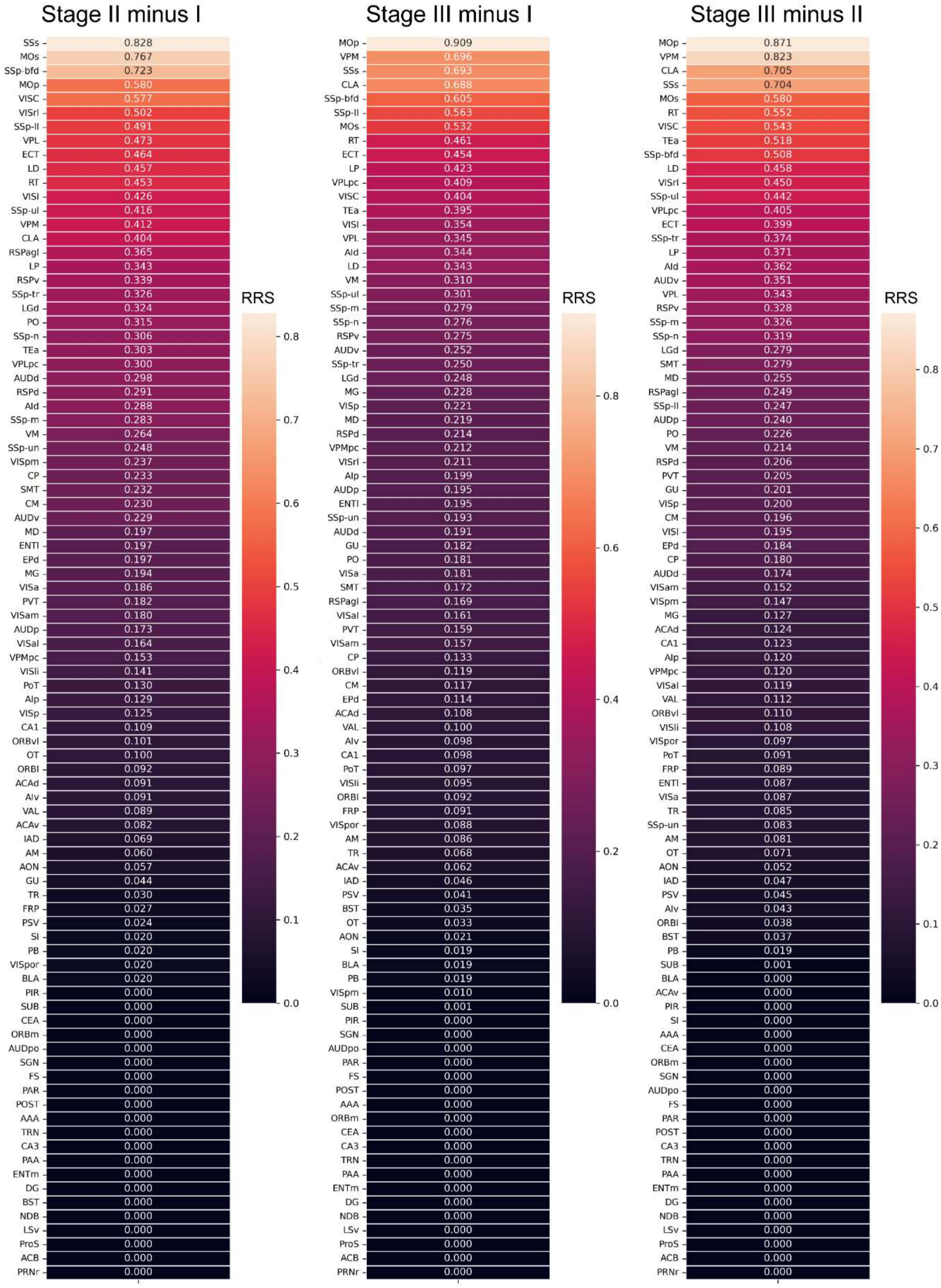
Regional Reconfiguration Score (RRS) of brain regions derived from difference matrices between behavioral states.

**Figure S10.**
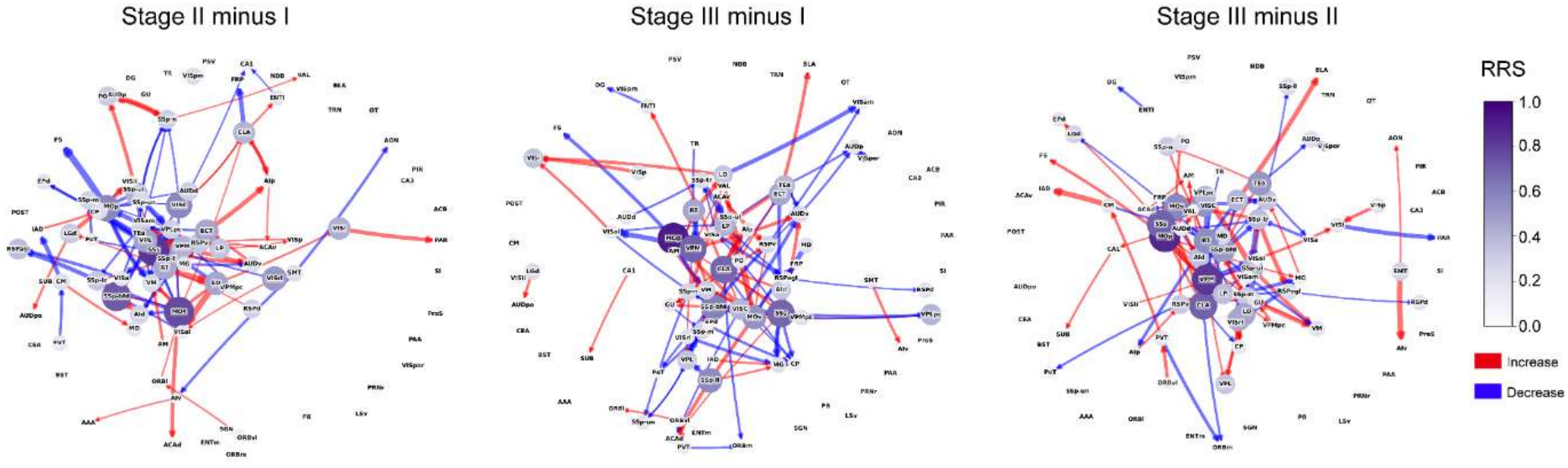
Differential connectivity networks corresponding to Stage I–III. Node size reflects regional importance within the differential network, and node color indicates Regional Reconfiguration Score (RRS). Edge color denotes the direction of the FC-weight change, and edge width is proportional to its absolute magnitude. To improve visualization clarity, only the top 120 connections with the largest absolute differential connectivity values were retained for network display.

**Figure S11.**
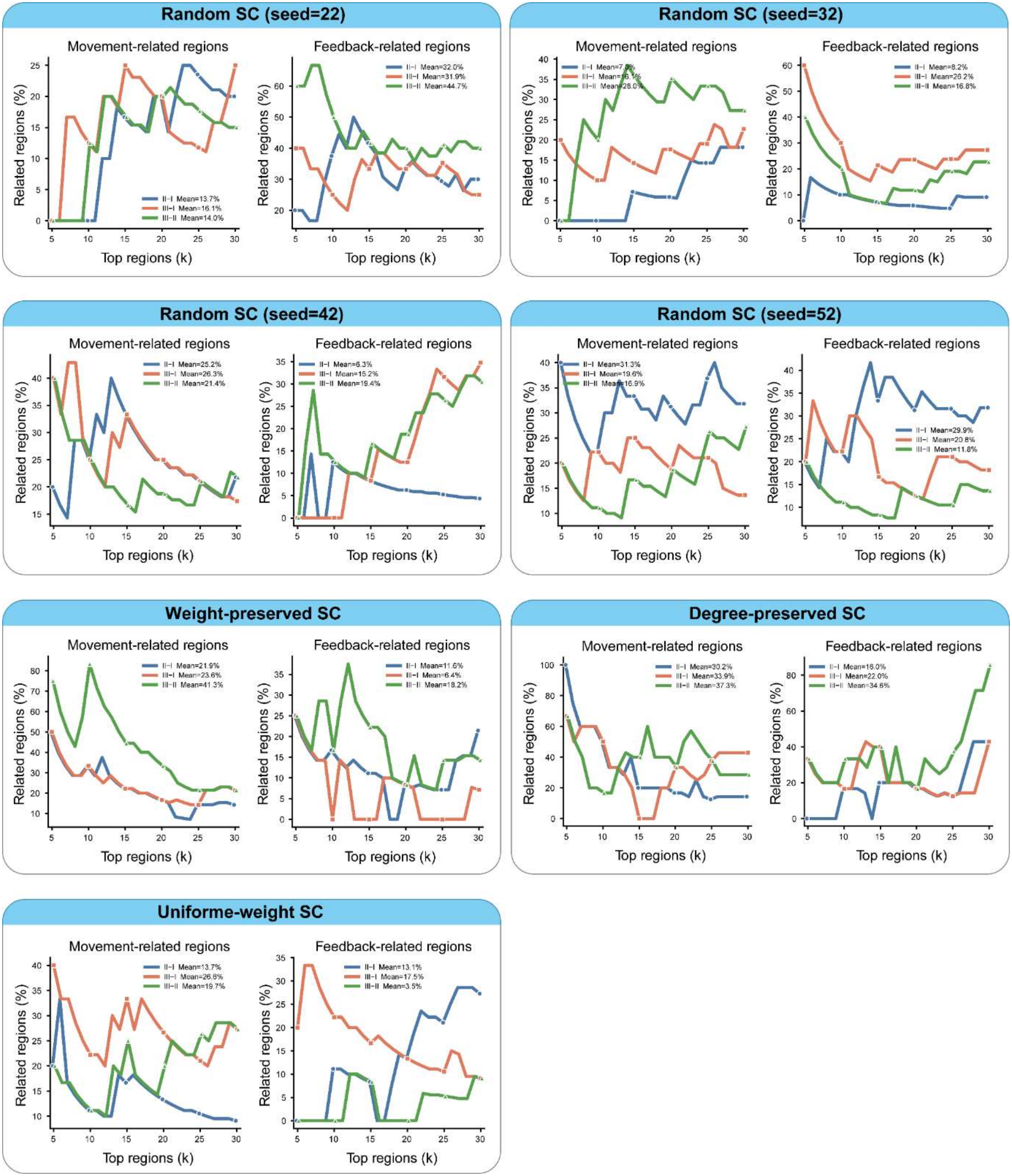
Functional composition of highly reconfigured regions under alternative structural priors. For each structural-control condition (Random SC, Weight-preserved SC, Degree-preserved SC, Uniform-weight SC), the proportion of movement-related (left) and feedback-related (right) regions among the top k RRS-ranked regions is shown. Random SC results are shown for four additional random seeds (22, 32, 42 and 52), with seed 12 presented in **Fig. 5H**. Blue, orange, and green represent Stage II−I, Stage III−I, and Stage III−II, respectively. Mean values indicate the average proportion across the displayed k range (5–30).

**Figure S12.**
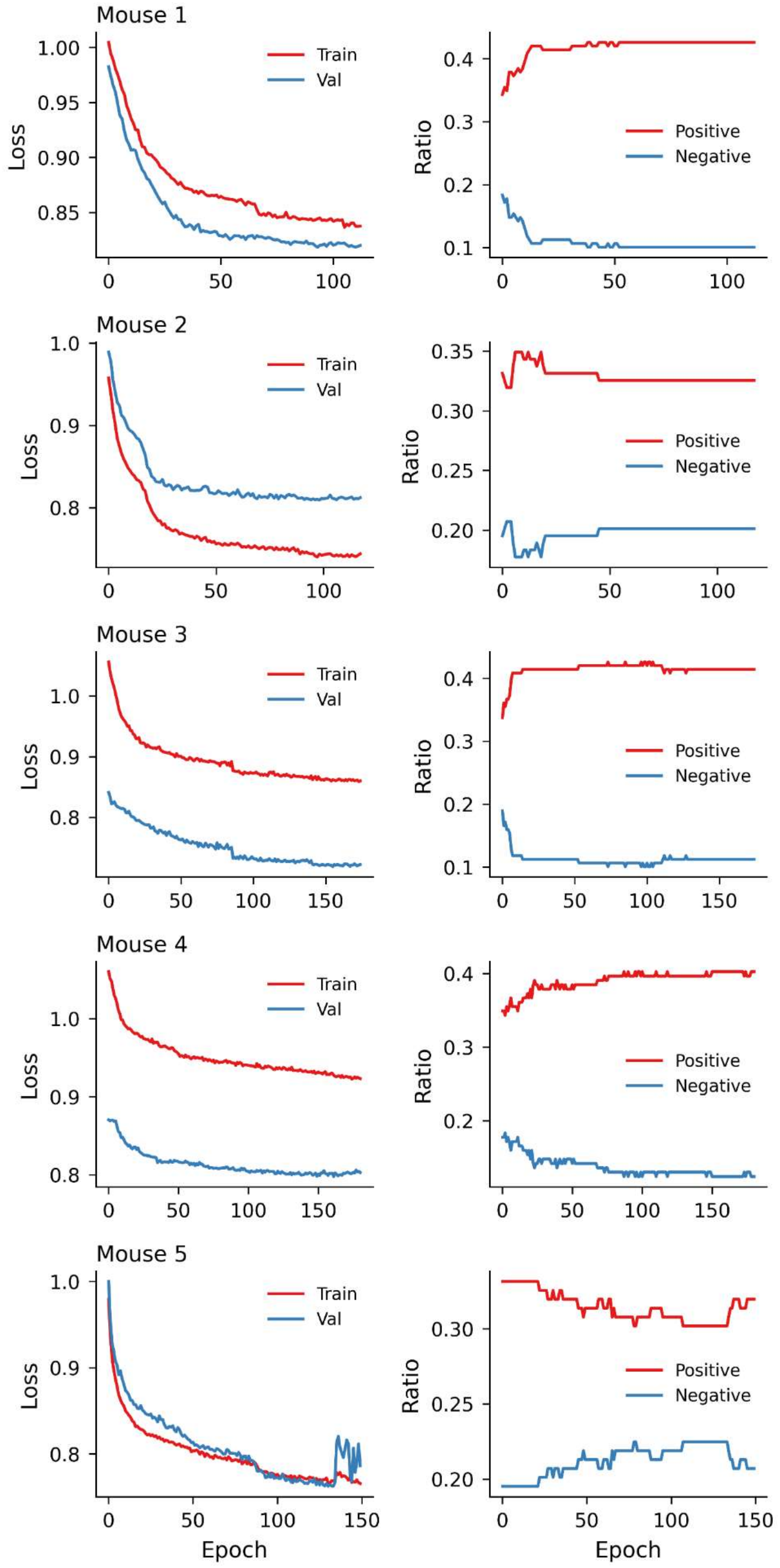
Training loss trajectories of NEXUS across mice during spontaneous exploration, together with the evolution of positive and negative values in the inferred connectivity matrices across training epochs.

**Figure S13.**
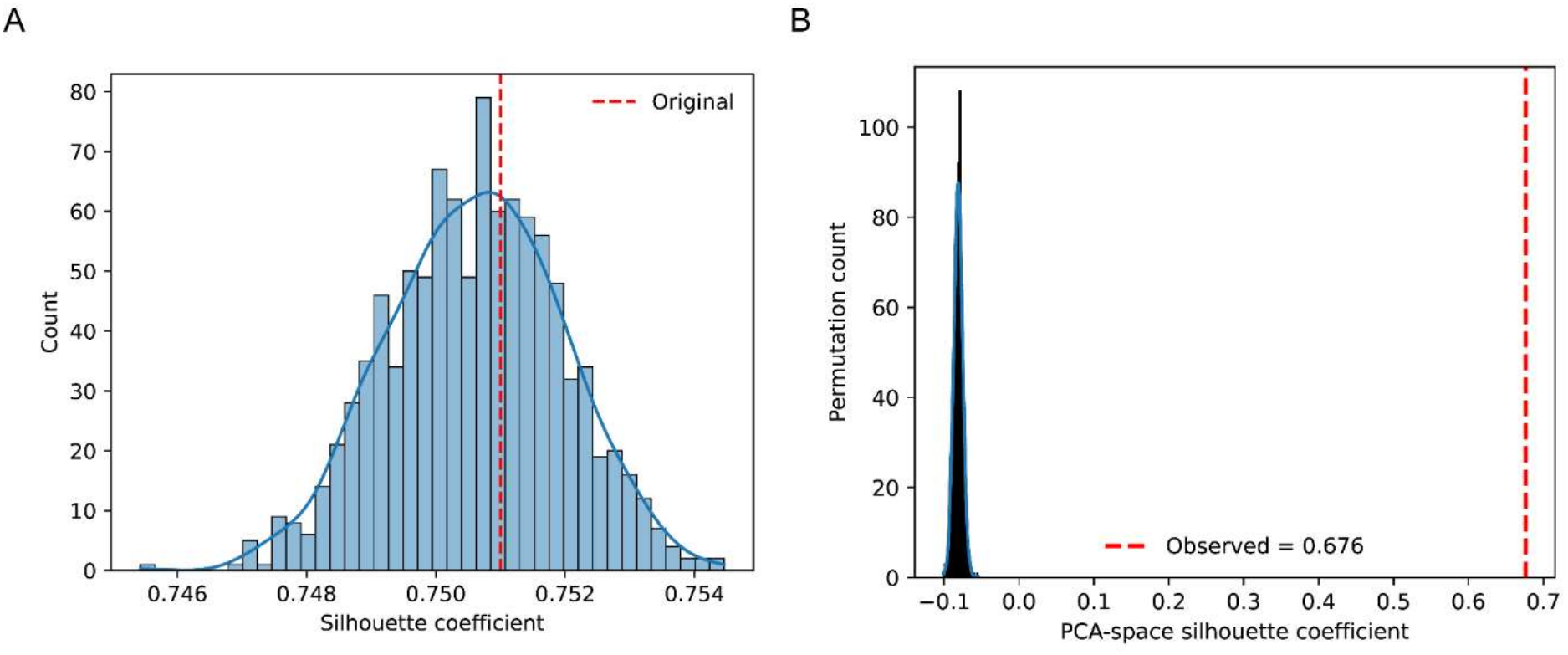
Robustness assessment of recording-specific network separation. **A**, Bootstrap assessment of UMAP-based separation. In each of 1,000 iterations, 80% of observations were sampled with replacement from the original two-dimensional UMAP embedding, and the silhouette coefficient was recalculated using the sampled coordinates and mouse labels. UMAP was not refitted during resampling. **B**, Permutation-based assessment of cluster separation in PCA space. Cluster labels were randomly permuted to generate a null distribution of silhouette coefficients.

***Supplementary Note 1***. *Attribution of SciDraw illustrations*

| **Figure** | **Illustration** | **Creator** | **Source** | **Modification** |
|---|---|---|---|---|
| Fig. 1C | Visual stimulation | Luigi Petrucco | https://doi.org/10.5281/zenodo.3925903 | Removed brain elements |
| Fig. 1C | Movement | Lex Kravitz, Ethan Tyler | https://doi.org/10.5281/zenodo.3925973 | Removed arrows and tabletop |
| Fig. 1C | Feedback | Lex Kravitz, Ethan Tyler | https://doi.org/10.5281/zenodo.3926069 | – |
| Fig. 1C | Water droplet | Akshay Markanday | https://doi.org/10.5281/zenodo.3925935 | – |

## Notes

### Competing Interest Statement

The authors have declared no competing interest.

## References

1 Akam, T., Rodrigues-Vaz, I., Marcelo, I., Zhang, X., Pereira, M., Oliveira, R.F., Dayan, P., and Costa, R.M. (2021). The anterior cingulate cortex predicts future states to mediate model-based action selection. Neuron 109, 149–163.e147.

2 Allen, E.A., Damaraju, E., Plis, S.M., Erhardt, E.B., Eichele, T., and Calhoun, V.D. (2014). Tracking whole-brain connectivity dynamics in the resting state. Cerebral cortex 24, 663–676.

3 Alreja, A., Nemenman, I., and Rozell, C.J. (2022). Constrained brain volume in an efficient coding model explains the fraction of excitatory and inhibitory neurons in sensory cortices. PLoS Comput Biol 18, e1009642.

4 Anastasiou, A., Cribben, I., and Fryzlewicz, P. (2022). Cross-covariance isolate detect: A new change-point method for estimating dynamic functional connectivity. Med Image Anal 75, 102252.

5 Beiran, M., and Litwin-Kumar, A. (2025). Prediction of neural activity in connectome-constrained recurrent networks. Nat Neurosci 28, 2561–2574.

6 Bernklau, T.W., Righetti, B., Mehrke, L.S., and Jacob, S.N. (2024). Striatal dopamine signals reflect perceived cue–action–outcome associations in mice. Nature Neuroscience 27, 747–757.

7 Blondel, V.D., Guillaume, J.-L., Lambiotte, R., and Lefebvre, E. (2008). Fast unfolding of communities in large networks. Journal of statistical mechanics: theory and experiment 2008, P10008.

8 Breakspear, M. (2017). Dynamic models of large-scale brain activity. Nature neuroscience 20, 340–352.

9 Cao, F., Park, S., Pauli, J.L., Seo, E.Y., Nguyen, A.-D., and Palmiter, R.D. (2025). Gustatory thalamic neurons mediate aversive behaviors. Nature Communications 16, 8517.

10 Catanese, J., and Jaeger, D. (2021). Premotor ramping of thalamic neuronal activity is modulated by nigral inputs and contributes to control the timing of action release. The Journal of Neuroscience 41, 1878–1891.

11 Cechetto, D.F., and Saper, C.B. (1987). Evidence for a viscerotopic sensory representation in the cortex and thalamus in the rat. Journal of Comparative Neurology 262, 27–45.

12 Chen, X., Gabitto, M., Peng, Y., Ryba, N.J., and Zuker, C.S. (2011). A gustotopic map of taste qualities in the mammalian brain. Science 333, 1262–1266.

13 Cregg, J.M., Sidhu, S.K., Leiras, R., and Kiehn, O. (2024). Basal ganglia–spinal cord pathway that commands locomotor gait asymmetries in mice. Nature neuroscience 27, 716–727.

14 Etemadyrad, N., Gao, Y., Li, Q., Guo, X., Krueger, F., Lin, Q., Qiu, D., and Zhao, L. (2024). Functional Connectivity Prediction With Deep Learning for Graph Transformation. IEEE Trans Neural Netw Learn Syst 35, 4862–4875.

15 Findling, C., Hubert, F., Laboratory, I.B., Acerbi, L., Benson, B., Benson, J., Birman, D., Bonacchi, N., Buchanan, E.K., and Bruijns, S. (2025). Brain-wide representations of prior information in mouse decision-making. Nature 645, 192–200.

16 Giovannucci, A., Friedrich, J., Gunn, P., Kalfon, J., Brown, B.L., Koay, S.A., Taxidis, J., Najafi, F., Gauthier, J.L., and Zhou, P. (2019). CaImAn an open source tool for scalable calcium imaging data analysis. elife 8, e38173.

17 Goubran, M., Leuze, C., Hsueh, B., Aswendt, M., Ye, L., Tian, Q., Cheng, M.Y., Crow, A., Steinberg, G.K., McNab, J.A., et al. (2019). Multimodal image registration and connectivity analysis for integration of connectomic data from microscopy to MRI. Nat Commun 10, 5504.

18 Guo, C., Xie, M., Qiu, G., Lu, J., Liu, Y., Qu, L., Huang, Y., Guo, Z., Tian, J., Lin, J., et al. (2026). Cortex-wide single-cell activity mapping in freely moving mice. bioRxiv. 10.64898/2026.10.08.755518

19 Heilbronner, S.R., Reid, R.C., Casta, T.K., and Pestilli, F. (2026). Reconstructing the human brain’s wiring diagram from axons up. Trends Neurosci 49, 8–19.

20 Hindriks, R., Adhikari, M.H., Murayama, Y., Ganzetti, M., Mantini, D., Logothetis, N.K., and Deco, G. (2016). Can sliding-window correlations reveal dynamic functional connectivity in resting-state fMRI? Neuroimage 127, 242–256.

21 Hochreiter, S., and Schmidhuber, J. (1997). Long Short-Term Memory. Neural Computation 9, 1735–1780.

22 Hutchison, R.M., Womelsdorf, T., Allen, E.A., Bandettini, P.A., Calhoun, V.D., Corbetta, M., Della Penna, S., Duyn, J.H., Glover, G.H., and Gonzalez-Castillo, J. (2013). Dynamic functional connectivity: promise, issues, and interpretations. Neuroimage 80, 360–378.

23 Iascone, D.M., Li, Y., Sümbül, U., Doron, M., Chen, H., Andreu, V., Goudy, F., Blockus, H., Abbott, L.F., Segev, I., et al. (2020). Whole-Neuron Synaptic Mapping Reveals Spatially Precise Excitatory/Inhibitory Balance Limiting Dendritic and Somatic Spiking. Neuron 106, 566–578.e568.

24 International Brain Laboratory, et al. (2025). A brain-wide map of neural activity during complex behaviour. Nature 645, 177–191.

25 Jiang, S., Wang, L., Yun, Z., Chen, H., Liu, L., Yao, J., and Peng, H. (2025). NeuroXiv: AI-powered open databasing and dynamic mining of brain-wide neuron morphometry. Nature Methods 22, 1195–1198.

26 Karan, P., Reymbaut, A., Gilbert, G., and Descoteaux, M. (2022). Bridging the gap between constrained spherical deconvolution and diffusional variance decomposition via tensor-valued diffusion MRI. Med Image Anal 79, 102476.

27 Kipf, T.N., and Welling, M. (2016). Semi-supervised classification with graph convolutional networks. arXiv preprint 1609.02907.

28 Lappalainen, J.K., Tschopp, F.D., Prakhya, S., McGill, M., Nern, A., Shinomiya, K., Takemura, S.-y., Gruntman, E., Macke, J.H., and Turaga, S.C. (2024). Connectome-constrained networks predict neural activity across the fly visual system. Nature 634, 1132–1140.

29 Le, Z., Huang, C., Zhang, W., Liu, D., Ren, J., and Yao, H. (2026). Control of associative learning by the mediodorsal thalamus-orbitofrontal cortex circuit. Nature Communications 17, 9175.

30 Ledoit, O., and Wolf, M. (2004). A well-conditioned estimator for large-dimensional covariance matrices. Journal of Multivariate Analysis 88, 365–411.

31 Liu, Z.-Q., Luppi, A.I., Hansen, J.Y., Tian, Y.E., Zalesky, A., Yeo, B.T., Fulcher, B.D., and Misic, B. (2025). Benchmarking methods for mapping functional connectivity in the brain. Nature Methods 22, 1593–1602.

32 Livneh, Y., Sugden, A.U., Madara, J.C., Essner, R.A., Flores, V.I., Sugden, L.A., Resch, J.M., Lowell, B.B., and Andermann, M.L. (2020). Estimation of current and future physiological states in insular cortex. Neuron 105, 1094–1111.e1010.

33 Luppi, A.I., Sanz Perl, Y., Vohryzek, J., Ali, H., Mediano, P.A.M., Rosas, F.E., Milisav, F., Suárez, L.E., Gini, S., Gutierrez-Barragan, D., et al. (2026). Competitive interactions shape mammalian brain network dynamics and computation. Nature Neuroscience 29, 915–933.

34 Lurie, D.J., Kessler, D., Bassett, D.S., Betzel, R.F., Breakspear, M., Kheilholz, S., Kucyi, A., Liégeois, R., Lindquist, M.A., and McIntosh, A.R. (2020). Questions and controversies in the study of time-varying functional connectivity in resting fMRI. Network neuroscience 4, 30–69.

35 McInnes, L., Healy, J., and Melville, J. (2018). Umap: Uniform manifold approximation and projection for dimension reduction. arXiv preprint 1802.03426.

36 Pachitariu, M., Steinmetz, N., Kadir, S., Carandini, M., and Harris, K. (2016). Fast and accurate spike sorting of high-channel count probes with KiloSort (Advances in neural information processing systems).

37 Pearson, K. (1895). Note on Regression and Inheritance in the Case of Two Parents. Proceedings of the Royal Society of London 58, 240–242.

38 Pnevmatikakis, E.A., and Giovannucci, A. (2017). NoRMCorre: An online algorithm for piecewise rigid motion correction of calcium imaging data. Journal of neuroscience methods 291, 83–94.

39 Qi, X., Muñoz-Castañeda, R., Yue, Y., Xiao, S., Ding, L., Narasimhan, A., Chen, X., Wang, W., Li, Y., Elowsky, C., et al. (2025). Confocal Airy beam oblique light-sheet tomography for brain-wide cell type distribution and morphology. Nature Methods 22, 2622–2630.

40 Qu, L., Zhao, S., Huang, Y., Ye, X., Wang, K., Liu, Y., Liu, X., Mao, H., Hu, G., and Chen, W. (2024). Self-inspired learning for denoising live-cell super-resolution microscopy. Nature Methods 21, 1895–1908.

41 Romero, S., Hight, A.E., Clayton, K.K., Resnik, J., Williamson, R.S., Hancock, K.E., and Polley, D.B. (2020). Cellular and widefield imaging of sound frequency organization in primary and higher order fields of the mouse auditory cortex. Cerebral Cortex 30, 1603–1622.

42 Rubinov, M., and Sporns, O. (2011). Weight-conserving characterization of complex functional brain networks. NeuroImage 56, 2068–2079.

43 Rubio-Teves, M., Martín-Correa, P., Alonso-Martínez, C., Casas-Torremocha, D., García-Amado, M., Timonidis, N., Sheiban, F.J., Bakker, R., Tiesinga, P., and Porrero, C. (2024). Beyond barrels: diverse thalamocortical projection motifs in the mouse ventral posterior complex. The Journal of Neuroscience 44, e1096242024.

44 Schoenbaum, G., Roesch, M.R., Stalnaker, T.A., and Takahashi, Y.K. (2009). A new perspective on the role of the orbitofrontal cortex in adaptive behaviour. Nature Reviews Neuroscience 10, 885–892.

45 Shannon, C.E. (1948). A Mathematical Theory of Communication. Bell System Technical Journal 27, 379–423.

46 Shapson-Coe, A., Januszewski, M., Berger, D.R., Pope, A., Wu, Y., Blakely, T., Schalek, R.L., Li, P.H., Wang, S., and Maitin-Shepard, J. (2024). A petavoxel fragment of human cerebral cortex reconstructed at nanoscale resolution. Science 384, eadk4858.

47 Shine, J.M., Bissett, P.G., Bell, P.T., Koyejo, O., Balsters, J.H., Gorgolewski, K.J., Moodie, C.A., and Poldrack, R.A. (2016). The dynamics of functional brain networks: integrated network states during cognitive task performance. Neuron 92, 544–554.

48 Siegle, J.H., Jia, X., Durand, S., Gale, S., Bennett, C., Graddis, N., Heller, G., Ramirez, T.K., Choi, H., Luviano, J.A., et al. (2021). Survey of spiking in the mouse visual system reveals functional hierarchy. Nature 592, 86–92.

49 Spearman, C. (1904). The Proof and Measurement of Association between Two Things. The American Journal of Psychology 15, 72–101.

50 Steinmetz, N.A., Zatka-Haas, P., Carandini, M., and Harris, K.D. (2019). Distributed coding of choice, action and engagement across the mouse brain. Nature 576, 266–273.

51 Suárez, L.E., Markello, R.D., Betzel, R.F., and Misic, B. (2020). Linking structure and function in macroscale brain networks. Trends in cognitive sciences 24, 302–315.

52 Tanner, J., Faskowitz, J., Teixeira, A.S., Seguin, C., Coletta, L., Gozzi, A., Mišić, B., and Betzel, R.F. (2024). A multi-modal, asymmetric, weighted, and signed description of anatomical connectivity. Nature Communications 15, 5865.

53 Taylor, J.A., Hasegawa, M., Benoit, C.M., Freire, J.A., Theodore, M., Ganea, D.A., Innocenti, S.M., Lu, T., and Gründemann, J. (2021). Single cell plasticity and population coding stability in auditory thalamus upon associative learning. Nature communications 12, 2438.

54 Van Essen, D.C., Ugurbil, K., Auerbach, E., Barch, D., Behrens, T.E., Bucholz, R., Chang, A., Chen, L., Corbetta, M., and Curtiss, S.W. (2012). The Human Connectome Project: a data acquisition perspective. Neuroimage 62, 2222–2231.

55 Vaswani, A., Shazeer, N., Parmar, N., Uszkoreit, J., Jones, L., Gomez, A.N., Kaiser, Ł., and Polosukhin, I. (2017). Attention is all you need. Advances in neural information processing systems 30.

56 Vinh, N., Epps, J., and Bailey, J. (2010). Information Theoretic Measures for Clusterings Comparison: Variants, Properties, Normalization and Correction for Chance. Journal of Machine Learning Research 11, 2837–2854.

57 Vyas, S., Golub, M.D., Sussillo, D., and Shenoy, K.V. (2020). Computation through neural population dynamics. Annual review of neuroscience 43, 249–275.

58 Wang, Q., Ding, S.-L., Li, Y., Royall, J., Feng, D., Lesnar, P., Graddis, N., Naeemi, M., Facer, B., Ho, A., et al. (2020). The Allen Mouse Brain Common Coordinate Framework: A 3D Reference Atlas. Cell 181, 936–953.e920.

59 Xiong, F., Liu, L., and Peng, H. (2025). Reconstruction of a connectome of single neurons in mouse brains by cross-validating multi-scale multi-modality data. Nature Methods 22, 2670–2683.

60 Yao, Z., van Velthoven, C.T.J., Kunst, M., Zhang, M., McMillen, D., Lee, C., Jung, W., Goldy, J., Abdelhak, A., Aitken, M., et al. (2023). A high-resolution transcriptomic and spatial atlas of cell types in the whole mouse brain. Nature 624, 317–332.

61 Yeh, F.C. (2022). Population-based tract-to-region connectome of the human brain and its hierarchical topology. Nat Commun 13, 4933.

62 Zingg, B., Hintiryan, H., Gou, L., Song, M.Y., Bay, M., Bienkowski, M.S., Foster, N.N., Yamashita, S., Bowman, I., and Toga, A.W. (2014). Neural networks of the mouse neocortex. Cell 156, 1096–1111.

